# Chemical fixation enables single-cell proteomics of infectious virus-containing samples

**DOI:** 10.64898/2026.12.03.770486

**Authors:** Stephen Holmes, Leandro Xavier Neves, Maximilian Erdmann, Rebekah Penrice-Randal, Philip J. Brownridge, Luc G. Elliott, Edward I. Patterson, Daniel J. Rigden, Grant L. Hughes, Edward Emmott

## Abstract

Mass spectrometry-based single-cell proteomics (SCP) can now resolve protein-level differences between individual cells to a depth of several thousand proteins per cell, but its application to infectious agents is limited more by safe-handling considerations than by sensitivity. Current workflows typically dispense and digest live, unfixed cells in open instrumentation, and the aerosol risk this carries is incompatible with pathogens requiring containment. Chemical fixation offers one route around this constraint, provided it both inactivates the pathogen and quantitatively preserves the proteome state. Here we evaluate three fixation regimes – 1% formaldehyde, 80% methanol, and sequential formaldehyde and methanol fixation against unfixed cells in paired bulk and single-cell experiments using a HEK-293T/A549 two-cell-line model. At bulk level, all three approaches gave comparable peptide and protein identifications, with 7,629 of 7,878 protein groups common to all four conditions, and preserved the differential expression between the cell lines (Spearman ρ of 0.78-0.84). At the single-cell level, combined formaldehyde and methanol fixation matched or exceeded unfixed cells for median peptide identifications (1,398 vs 1,384 per cell), signal intensity, quantitative precision, and gave the clearest separation of the two cell lines (silhouette 0.64 vs 0.55). Assessing viral inactivation by TCID_50_ over two blind passages, formaldehyde and methanol fixation did not fully inactivate infectious viruses, whereas the combined formaldehyde and methanol fixation approach eliminated detectable infectivity for both the enveloped human coronavirus 229E and non-enveloped murine norovirus. By applying this combined fixation approach to single-cell proteomic analysis of human coronavirus 229E infected Huh7 cells, we quantified 9,152 peptides from 3,221 proteins across 1070 single cells, resolving a continuous gradient of viral protein expression in which 10% of cells carried a disproportionate amount of viral signal. Fixation therefore enables single-cell virology at the protein level.

## Introduction

Positive-sense RNA viruses are obligate intracellular parasites whose replication is often regulated at the protein level through proteolysis (1–4). A range of viral and host proteins perform genome replication, immune evasion, and virion assembly, and their abundance, modification state, and proteolytic processing determine infection outcomes. RNA transcript measurements are an imperfect proxy for protein levels in general, and this is even truer when investigating systems that are intrinsically reliant on individual proteoforms of viral and host proteins that cannot be distinguished at the RNA level (5, 6).

Coronaviruses and caliciviruses translate the proteins required for their replication as large polyproteins that are cleaved by viral proteases into functionally distinct cleavage products, so a single transcript gives rise to a stoichiometrically regulated set of mature proteins and cleavage intermediates that no RNA measurement can distinguish (1–4). Measuring proteins is essential for single-cell virology studies of such viruses.

Viral infection is known to be remarkably heterogeneous between cells (7). Single-cell transcriptomics has shown that within synchronously infected cultures, individual cells can differ by orders of magnitude in viral RNA content, that a minority of cells produce most viral progeny, and that abortive and productive infections can co-exist within the same experimental well. These observations have reframed viral phenotypes as distributions rather than population averages. Equivalent protein-level descriptions, however, have remained largely absent because, until recently, the sensitivity required to quantify thousands of proteins in single cells did not exist.

New mass spectrometry-based single-cell proteomics methods have significantly alleviated this limitation (8, 9). Multiplexed workflows such as SCoPE2 permit the quantification of thousands of proteins per cell (10–12), at a throughput of hundreds to thousands of cells per day. Recent advances in mass spectrometry instrumentation enable even deeper coverage with label-free proteomics (13, 14), though throughput lags behind multiplexed analysis and has only recently shown major gains. Multiple sample-preparation approaches, including automated droplet-based implementations on the cellenONE instrument such as nPOP, have made sample handling reproducible at scale (12, 15), and targeted acquisition methods such as pSCoPE enable sensitive, reproducible detection of hundreds to thousands of peptides of interest (15). Analysis methods have matured in parallel, with the example of scplainer – which applies linear models fitted to peptide-level data (16), avoiding imputation and able to handle the batch structures intrinsic to large SCP designs. Community reporting recommendations now also provide guidance as to the QC evidence an SCP experiment should provide (17). Applying this toolkit to the study of viral infection is an obvious next step (7).

A key barrier to the application of SCP to virology research is now practical rather than analytical. Typical approaches for SCP sample preparation operate on suspensions of live cells in instrumentation that has the potential to produce aerosols. These instruments are rarely situated in high-containment laboratories, which can exclude investigating biology that would otherwise greatly benefit from single-cell analysis. If samples can be rendered non-infectious before sample preparation for SCP, these experiments become tractable for a much broader range of labs and instrumentation.

Chemical fixation is the obvious candidate to resolve the issues posed by infectious samples, with precedent in single-cell studies, proteomics, and virology. In single-cell transcriptomics, methanol (18) and formaldehyde fixation (19) are established methods to decouple sample collection from library preparation, and have been used to render virus-infected cultures safe for downstream processing (19). In proteomics, ‘in-cell digestion’ of fixed samples recovers quantitative proteomic data from low cell numbers (20), and formaldehyde and methanol are long-established inactivating agents in virology (21). Several recent studies have applied fixation to SCP by mass spectrometry analysis directly: together they show that fixation preserves the single-cell proteome and drug-induced perturbations through sorting and sample preparation, and that fixed cells and tissues can be analysed with both retained or reversed crosslinking (22–25). These studies are primarily motivated by logistics, focusing on enabling laboratories to transport samples to specialist facilities capable of SCP analysis or preventing sample degradation during prolonged sorting. None of these papers addresses whether fixation methods that preserve the proteome also render an infectious sample safe, which is a separate criterion from fixation for SCP analysis, and fixation conditions optimal for one may not be sufficient for the other.

In this work we evaluate this question directly. We compare 1% formaldehyde – a common approach in proteomics (22, 25), 80% methanol – a method from 10x genomics sample preparation (18), and combined formaldehyde and methanol fixation – a method previously published for low input proteomics as ‘in-cell digestion’ (20). We evaluate these approaches firstly for proteome integrity at bulk and single-cell level in a two-cell line model and then assess viral inactivation by TCID_50_ across two blind passages for both the enveloped coronavirus HCoV-229E and the non-enveloped calicivirus MNV. Only the combined fixation approach satisfies both proteome integrity and viral inactivation requirements. We apply this fixation method to the single-cell proteomic analysis of HCoV-229E-infected Huh7 cells to show that SCP of fixed cells resolves the distribution of viral protein load across single cells and identifies host proteins that covary with protein load. To our knowledge, these data represent the first evaluation of fixation for SCP through a joint lens of proteome quality and pathogen inactivation, and the first application of SCP by LC-MS/MS to single-cell virology.

## Materials & Methods

### Cell culture

Huh7, a human hepatoma cell line was a gift from Prof. Andrew Davidson (Bristol), HEK-293-T, a human embryonic kidney cell line expressing the SV40 large T antigen was a gift from Prof. Julian Hiscox (Liverpool), BV-2 cells, a murine microglial cell line were a gift from Prof. Ian Goodfellow (University of Cambridge), and A549-ACE2 cells, a human lung adenocarcinoma cell line overexpressing human ACE2 (referred to as A549 cells in this work) were a gift from Prof. Olivier Schwartz (Institut Pasteur). Cell cultures were maintained in Dulbecco’s Modified Eagle Medium, high glucose, L-glutamine, sodium pyruvate (DMEM, Sigma-Aldrich) supplemented with foetal bovine serum to a final concentration of 10% (FBS, Gibco, ThermoFisher). Huh7 cells were supplemented with 1 % MEM Non-Essential Amino Acids Solution (NEAA, Gibco, ThermoFisher), and all cells were supplemented with 1% penicillin/streptomycin (Gibco, ThermoFisher). Cell cultures were maintained in a humidified atmosphere at 37 °C and 5% CO_2_, tested monthly for mycoplasma, and confirmed negative.

### Chemical Fixation of Cells

Cells were harvested and washed three times in D-PBS (Gibco, Thermo Fisher) and counted prior to fixation. Unfixed (U) cells were compared with three fixation approaches. Formaldehyde (F) fixation involved resuspending cells in a fresh 1% (v/v) solution of formaldehyde made from a 16% methanol-free stock, diluted in D-PBS, and incubated for 10 minutes at room temperature with gentle agitation. For the sequential formaldehyde-methanol (FM) fixation, the formaldehyde-fixed cells were pelleted at 220 x g, and resuspended in 90% (v/v) methanol in D-PBS for a further 10 minutes at room temperature. For methanol-only fixation (M), 4 volumes of ice-cold methanol were added dropwise to cells resuspended in one volume of D-PBS, with gentle agitation, to achieve a final methanol concentration of 80% (v/v). The cells were then held on ice for 15 minutes. All fixed samples were washed three more times in D-PBS to remove traces of fixative, and unfixed cells underwent the same number of washes.

### Virus culture

Human coronavirus (HCoV-229E) was propagated using Huh7 cells (.fasta sequence provided with the PRIDE deposition). Sub-confluent monolayers were infected at a multiplicity of infection (MOI) of 0.001 and maintained at 33 °C in Minimum Essential Media, Earle’s salts (MEM, Gibco, ThermoFisher) and supplemented with 2 % FBS, 1 % GlutaMAX supplement (Gibco, ThermoFisher), 1 % NEAA, 1 mM sodium pyruvate (Sigma-Aldrich) and 20 mM HEPES pH 7.2 - 7.6 (Corning). Murine norovirus (MNV)(26) working stocks were generated by growing virus in BV-2 cells at 37 °C. Subconfluent monolayers (∼70-80%) were infected at an MOI of 0.01 in Dulbecco’s Modified Eagle Medium (DMEM, Gibco, ThermoFisher) supplemented with 10 % FBS, 1% NEAA and 1% Pen/strep for 1 h at 37 °C, with gentle agitation every 15 mins. After incubation, fresh media was added to a final volume of 30 ml / 175 cm2 growth area.

Virus-containing supernatant was harvested 1-2 days (MNV) or 4 - 5 days (HCoV-229E) post-infection, clarified by centrifugation, aliquoted and stored at – 80 °C. Infectious titres were determined using a 50 % tissue culture infectious dose (TCID_50_) assay, according to Spearman & Kaerber (27).

### Validation of chemical fixation for virus inactivation

To test inactivation of MNV-1 and HCoV-229E by different fixation methods, BV-2 cells or Huh7 cells were infected at an MOI of 1 with MNV-1 or HCoV-229E, respectively and incubated for 24 h. Infected cultures were then harvested and fixed as described in **Chemical Fixation of Cells**. To validate inactivation of virally infected cultures, fixed cell pellets were used to initiate blind passage. To reduce excessive cytotoxicity from residual fixative on fresh cell cultures, fixed cell pellets were washed thrice in DPBS prior to initiation of the seed passage p0. Cultures were incubated for 72 h (p0). Subsequent blind passages (P1 and P2) were initiated using 1/10 of the total previous culture, freeze-thawed to release intracellular virus. Infectious titres of all cultures were determined by TCID_50_ as described in **Virus Culture**.

### Infections for proteomics

HCoV-229E infections were performed using sub-confluent monolayers of Huh7 cells at an MOI of 1. Infections were maintained for 1 hr at 33 °C, after which the inoculum was removed, and the cultures were washed once with DPBS before replenishing with infection media. 20 hrs after infection, cells were harvested, fixed with FM, and prepared for single-cell proteomics as outlined in **Sample preparation for single-cell proteomic analysis by nPOP**.

### Sample preparation for bulk proteome analysis by SP3

Cells were lysed in SP3 lysis buffer (1% SDS, 1% NP40, 2x HALT protease inhibitor (Thermo Scientific), 100 mM HEPES pH 8) by heating to 95°C for 5 min, mixing at 1300rpm, then incubating for 5 min on ice. After incubation, Benzonase Nuclease (Sigma-Aldrich) was added to a final concentration of 1.25 U/μL. The mixture was incubated at 37 °C for 30 min at 1300 rpm; then 0.5 M EDTA was added to a final concentration of 1 mM.

Lysed samples were processed using a modified SP3 protocol (28). DTT was added to lysates to a final concentration of 4 mM, and the samples were incubated at 60 °C for 10 min at 1300 rpm. Iodoacetamide (IAM) was added to a final concentration of 14 mM and incubated for 30 mins at RT in the dark. DTT was added to a final concentration of 7 mM to quench excess IAM. 250 µg of Sera-Mag carboxylate-modified SpeedBeads (Cytiva; #45152105050250, #65152105050250) were added per 20 µg of protein lysate and mixed gently. Acetonitrile was added to a final concentration of 70% (v/v), and the mixture was incubated at RT for 20 minutes at 900 rpm. Using a magnetic rack, beads were washed twice with ethanol and twice with acetonitrile and then dried in a vacuum centrifuge to remove excess solvent. Beads were then resuspended in 200 mM HEPES, pH 8 and sonicated in a water bath for 5 minutes. Trypsin Gold (Promega) was added to a final concentration of 20 ng/µL and incubated at 37°C overnight. Samples were then desalted with a stage tip, as previously described (29).

### Sample preparation for single-cell proteomic analysis by nPOP

Carrier (126-labelled) and reference (127N-labelled) material was prepared as previously described (10), and used at a final 200 cell carrier, 5 cell reference. Single-cell preparation was performed on a cellenONE instrument as per the nPOP v2 method, with minor modifications (12). In brief, DMSO droplets were dispensed onto hydrophobic-coated glass slides, with cells then dispensed into these droplets for lysis. A mastermix consisting of 10 mM HEPES, 0.05% DDM was supplemented with trypsin to a final concentration of 100ng/µL. This was digested overnight at RT. TMTpro labels were then added to the individual droplets and incubated for 1 h, followed by quenching residual TMT by adding 1% HA and incubating for a further 1 h. Individual droplets comprising a TMT set were merged by adding a droplet containing 50% acetonitrile in MS-grade water and transferred to a 384-well plate, where the cells were combined with the carrier and reference material, dried down, and reconstituted in 1% formic acid, ready for LC-MS/MS injection.

### LC-MS/MS methods for bulk and single-cell analyses

Approximately 250 ng of bulk samples’ digests were analysed using an UltiMate 3000 UHPLC system coupled to a Q Exactive HF mass spectrometer (Thermo Fisher Scientific, Bremen, Germany) operating in positive mode. Liquid chromatography was performed using mobile phase A (0.1% formic acid in water, v/v) and mobile phase B (0.1% formic acid in acetonitrile, v/v), with an IonOpticks Aurora series 3 column (25cm x 75 µm, 1.7 µm C18 particles) as the stationary phase. Peptides were loaded onto the column at 200 nL min⁻¹ and 3.2% B for 11.5 min. The organic content was then increased linearly to 6.4% B over 12 min and then to 20% B over 57 min. The column was washed with 95% B for 3 min and re-equilibrated at 3.2% B for 13 min prior to the next injection. Eluting peptides were analysed by data-independent acquisition (DIA). Full MS survey scans were acquired over an *m*/*z* range of 450-1256 at a resolution of 240,000 (at *m*/*z* 200), with an AGC target of 3 × 10^6^ and a maximum injection time of 512 ms. Twenty DIA windows (20 *m*/*z* wide and spanning *m*/*z* 460-860) were acquired with an AGC target of 5 × 10^5^, automatic injection time control, prior to higher-energy collisional dissociation (HCD) at a normalised collision energy (NCE) of 30%. MS/MS spectra were acquired at a resolution of 60,000 (at *m*/*z* 200), with the first mass fixed at *m*/*z* 200.

Single-cell plexes were analysed using an UltiMate 3000 UHPLC system coupled to a Q Exactive HF mass spectrometer (Thermo Fisher Scientific, Bremen, Germany), as described above, but with MS acquisition adapted for the SCoPE2 experiment. In brief, eluting peptides were analysed by data-dependent acquisition (DDA), with full MS survey scans acquired over an m/z range of 450-1600 at a resolution of 120,000 (at *m*/*z* 200), with an AGC target of 1 × 10^6^ and a maximum injection time of 100 ms. The seven most abundant precursor ions were selected for fragmentation using a 0.7 Th isolation window and accumulated to an AGC target of 5 × 10⁴ (minimum intensity threshold: 6.7 × 10⁴) for up to 300 ms prior to higher-energy collisional dissociation (HCD) at a normalised collision energy (NCE) of 31%. MS/MS spectra were acquired at a resolution of 120,000, with the first mass fixed at *m*/*z* 110. Only precursor ions with charge states of 2+, 3+, or 4+ were selected for fragmentation, and dynamic exclusion was enabled for 30 seconds.

### Data processing

DIA .raw files of bulk proteome preparations were analysed in Spectronaut (version 19, Biognosys) using default BGS Factory settings. Spectral data from the A549-HEK experiment and Huh7 cells infected with HCoV-229E were interrogated against a reviewed human UniProt protein database (20,328 entries, downloaded 24/01/2025), plus additional HCoV-229E protein sequences for the bulk infection experiment. We generated HCoV-229E sequences from in-house nanopore sequencing and translated them using the ExPASy translation tool; both .fasta files are available through the PRIDE deposition.

Single-cell DDA files were processed using MaxQuant v2.6.7.0 (30, 31) using the *Reporter MS2* pipeline with lot-specific TMTpro correction factors. Enzyme specificity was set to trypsin (P1 = K|R, unless P1’= P), with up to 3 missed cleavage sites allowed. In addition to default TMTpro fixed modifications, methionine oxidation (+15.99 Da) and protein N-terminal acetylation (+42.01 Da) were allowed as variable modifications, with a max. of 5 variable modifications per peptide. PSM and protein False-Discovery Rate (FDR) were set to 1.0, as MaxQuant identifications were re-scored using Dart-ID (32) in downstream processing. Database search was performed using UniProt’s reviewed human and our in-house HCoV-229E proteome, as before. All other settings remained unchanged.

For open-searches to determine fixation-induced modifications. Raw files were processed in Fragpipe version 22.0 (33, 34). Raw files were searched against the UniProt human database as above. These were then combined with decoy sequences generated within FragPipe. Searches were performed using the open search default settings. We used the standard protease search parameters for trypsin and allowed up to 3 missed cleavages, and the false discovery rate (FDR) was set to 0.01.

### Data analysis – SCP analyses

Downstream data analysis was conducted in R (version 4.5.1), using the bioconductor scp package (35), and scpImaging package (36). ScpImaging was used for doublet detection based on micrograph images generated on the cellenONE as previously described, with empty, and multiplet ‘cells’ removed. Reverse database hits and contaminant proteins were removed; peptides were retained with PIF >0.7 and a DART-ID q-value of < 0.01. Cells were filtered based on their median reporter ion intensity, single-cell-to-carrier ratio and median coefficient of variation as previously described (11), and individual raw files had to contain a minimum of 4 cells post-filtering to be retained. The scplainer linear modelling approach (16) was employed for quantitative analysis, using the model formula “∼ 1 + MedianIntensity + quantCols + runCol + CellType”. Modelling was performed at the peptide level, and only peptides with n/p ratios of >= 2 were retained. ANOVA principal component analysis extended to linear models (APCA+) as implemented within the scplainer pipeline was used for dimensionality reduction. For the HCoV-229E scp dataset, an extra filter was applied, as this dataset had an additional small but diffuse population with a higher CV and lower median intensity, but not sufficiently so to permit adjusting the median CV and intensity filters without removing large numbers of otherwise suitable single cells. We judged this population to represent lower quality or failed cell preparation, and this population was removed prior to final modelling. We did not see equivalent populations for the HEK-293T/A549 comparison experiments.

Absolute accessible surface area for individual amino acid residues (ASA), Relative ASA (RASA) and pLDDT values were obtained on a human proteome-wide scale based on predicted protein structures from the AlphaFold Protein Structure Database v4(37). The ASA and RASA values were calculated from these protein structures using the OpenStructure Python library (38) with default arguments. Identified peptides were mapped to these data to obtain peptide average values. A pLDDT value of >= 70 was used as a proxy for structured protein regions. Proteins gained or lost under each fixation condition were compared for mean solvent accessibility and pLDDT both across all proteins and across shared proteins in the conditions being compared. Changes in solvent accessibility were assessed by a paired Wilcoxon test, and the distribution of peptides with average pLDDT scores of over or under 70 was assessed by a Fisher exact test with Benjamini-Hochberg correction.

### Infected cell classification

Per-cell viral load was defined as the median batch-corrected Log_2_ intensity of identified viral peptides. Cells with no viral peptide quantified were assigned a viral load of zero. Because isotopic carryover within a TMTpro-labelled cell can give mock cells an apparent viral signal, the 95^th^ percentile of the mock viral load distribution was taken as a floor for potential viral signal. Infected-plate cells over this floor were partitioned at the 80^th^ and 95% percentiles of that subset into low (n=244), high (n=46) and very high (n=16) viral load. Cells from the infected plate below that floor were classed as early if they had at least one discriminative peptide above that peptide’s 95^th^ percentile mock intensity (n=318), and the remainder were classed as bystander cells. We defined discriminative peptides as those with a mean intensity in high and very high cells that exceeded their mean in mock cells by at least 1 log_2_.

### Data analysis and availability

Data analysis was conducted in R, using the Bioconductor scp and scpImaging packages (35, 36). All scripts necessary to reproduce the analysis and figures in this manuscript are available from https://github.com/emmottlab/scpFixation_2026

The mass spectrometry proteomics data have been deposited to the ProteomeXchange Consortium via the PRIDE (39) partner repository with the dataset identifiers: PXD078889 and 10.6019/PXD078889 (HEK:A549 scp), PXD079135 and 10.6019/PXD079135 (Huh7 229E scp), PXD083716 (HEK:A549 bulk fixation), and PXD081532 (Huh7 229E bulk).”

### AI statement

Claude Code/Claude Science was used to support data analysis and consolidate code for readability. The authors have tested and take responsibility for the outputs.

## Results

### Fixation minimally impacts bulk proteome quality and identification

We evaluated three cellular fixation approaches, based on precedent in both proteomics and viral inactivation: 1% formaldehyde (F), 80% methanol (MO), and sequential formaldehyde (1%) followed by methanol (90%, FM) fixation. Formaldehyde crosslinks proteins through methylene bridges and is used here at a lower concentration than in standard fixation for histology or microscopy to limit crosslinking and the consequent obstruction of protease cleavage sites. Methanol fixation acts by a different mechanism, permeabilising the membrane and precipitating and partially denaturing protein, which can improve rather than impede protease access. Because the two mechanisms are complementary and their merits for proteome preservation and viral inactivation may differ, we assessed each alone and in combination.

We first tested the compatibility of these fixation methods with bulk proteomics using a two-cell-line model: HEK-293T embryonic kidney cells and A549, which provide a distinct proteome comparison against which to measure fixation-induced distortion. Samples were acquired by DIA, quantifying 7,878 protein groups across 31 samples, with a median of 7,068-7,173 proteins per sample in HEK-293T and 6,212-6,644 in A549 cells. The two cell lines separated along PC1 (44% of variance), with fixation condition contributing a smaller fraction of variance along PC2 (11.2%). Peptide and protein identifications, signal intensity, and coefficients of variation were comparable between fixed and unfixed samples (Fig. 1A-D, Fig. S2). Median protein identifications were 7,132 (unfixed) and 7,173 (FM) in HEK-293T and 6,212 (unfixed) and 6,644 (FM) in A549, with FM the deepest condition in both lines. Per-protein coefficients of variation were below 15% across conditions. Crucially, differential protein expression and the A549 vs HEK-293T contrast survived fixation. Log_2_ fold changes between the two cell lines correlated between unfixed and fixed cells with Spearman rho of 0.84 (F), 0.78 (M) and 0.8 (FM), with Jaccard indices of 0.66, 0.6 and 0.62 for the subset of proteins that were differentially expressed (Fig. 1E, F).

**Fig. 1.**
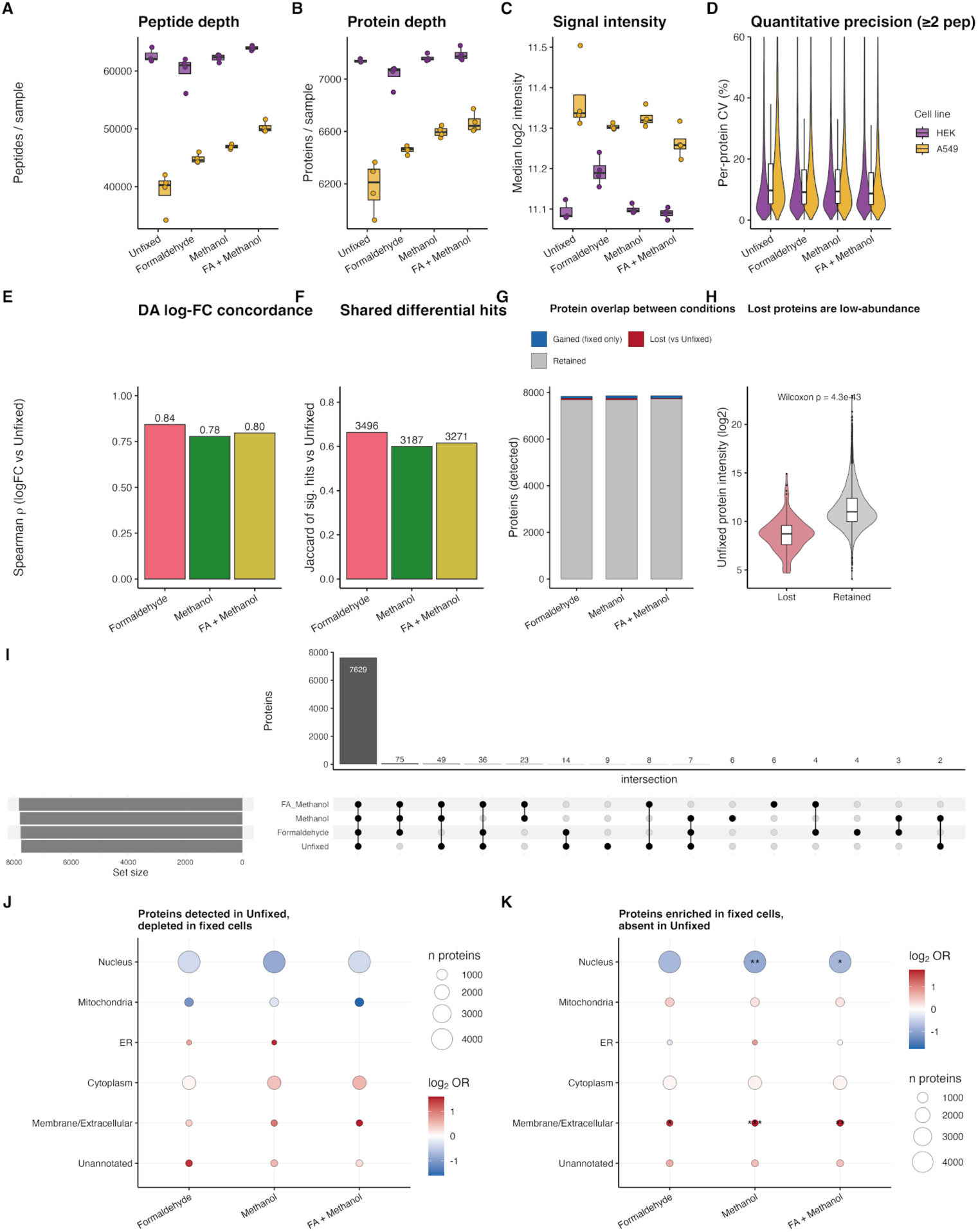
Chemical Fixation is compatible with bulk proteome analysis. HEK-293T cells and A549 cells were left unfixed (U) or fixed with 1% formaldehyde (F), 80% methanol (M), or with sequential formaldehyde (1%) and methanol (90%) fixation (FM) and analysed by library-free DIA (n = 4 except for unfixed, where n=3). A) Peptides identified per LC-MS/MS injection. B) Protein groups, C) Median log_2_ protein intensity, D) Per-protein CV, for proteins with >= 2 observed unique peptides. E) Spearman correlation of A549/HEK-293T log_2_ fold changes in each fixation condition vs. Unfixed cells. F) Jaccard index of differentially-expressed proteins identified in fixed vs. Unfixed cells. G) Fraction of proteins retained, lost, and gained upon fixation relative to unfixed cells. H) Protein intensity for those proteins lost upon fixation is significantly lower than that for retained proteins. I) UpSet plot of protein identifications across the four conditions. Subcellular compartment enrichment for proteins J) depleted, and K) gained upon fixation. OR is the Fisher exact test odds ratio; asterisks denote p < 0.05(*), <0.01(**) and <0.001(***).

In these bulk experiments, changes in protein identifications were minimal, with 97-99% of protein identifications in common, and a core set of 7,629 proteins quantified across all four experimental conditions (Fig. 1G, I). The subset of proteins that were lost upon fixation were strongly skewed towards lower-abundance proteins (Wilcoxon p = 4.3 x 10^-43^, Fig. 1H).

Fixation, especially formaldehyde-based fixation, can introduce artefactual protein modifications, primarily methylene adducts and crosslinks at nucleophilic side chains and peptide N-termini (40). We performed an open modification search to quantify possible artefactual post-translational modifications introduced by fixation by analysing DDA re-injections of the samples used for the prior DIA analyses (Fig. S3). The total fraction of modified peptide spectrum matches was consistent across unfixed and fixed cells, ranging from 21-24%, and was dominated by chemical and isotopic artefacts unrelated to fixation. Fixation therefore did not substantially increase the overall modification burden on the dataset (Fig S3A, C). A reactive carbonyl species is present in all three fixed preparations and absent from unfixed cells. It caps peptide N-termini (79–83% of sites) and cysteine thiols (the −45.02 Da bin, equivalent to +12 in place of carbamidomethyl) at comparable levels in all three conditions. Because trypsin generates peptide N-termini after the fixative is washed out, these adducts likely form during sample preparation from a carbonyl pool retained in the pellet, not during fixation. Formaldehyde adds an increment on top of this, confined here to HEK-293T. At less than 2.5% of PSMs, this represents a very minor cost of fixation and could be recovered through incorporating this modification as a variable modification in search strategies.

Lastly, we tested the hypothesis that fixation-induced crosslinking could impede protein unfolding and thus restrict the protease’s access to buried regions of proteins, biasing observed peptides toward solvent-accessible regions of the proteome. We tested this hypothesis by measuring per-residue solvent accessibility in models from the AlphaFold Protein Structure Database and pLDDT scores as a proxy for ordered/disordered sequences. At the bulk level, we saw no bias in peptide identifications by predicted solvent accessibility or in peptides derived from protein regions with pLDDT >= 70, used as a proxy for structured regions of a protein (Fig. S4A-D). Prior reports (22, 23) had suggested particular sensitivity of histone proteins to fixation, but at the bulk level, no statistically significant bias in the fraction of identified peptides corresponding to histone proteins was observed under our fixation conditions (Fig. S4E). Gross changes in the subcellular compartments from which proteins were identified were unchanged (Fig. S4F). Some modest changes were observed, with 32-68 proteins gained and 86-108 lost under each fixation condition, against the background of 7,754 proteins detected in unfixed cells.

Among proteins gained upon fixation, those reaching statistical significance included membrane and extracellular proteins, which were overrepresented; under methanol fixation, nuclear proteins were underrepresented (Fig. 1J). Among those proteins lost, no compartment reached statistical significance (Fig. 1K). However, the direction of change for both gains and losses was identical: membrane and extracellular proteins were enriched among proteins gained and lost, and nuclear proteins were underrepresented among proteins gained and lost upon fixation. This is consistent with sampling of proteins near the limit of detection, rather than an overall redistribution of the sampled proteome upon fixation.

### Multiple fixation methods are compatible with high-quality single-cell proteomics data

Having established that chemical fixation is compatible with bulk proteomic analyses, we asked whether the same holds at the single-cell level, where total protein input is significantly lower, and losses during sample preparation are correspondingly less forgiving. We employed the same HEK-293T/A549 cell comparison and prepared the samples for SCoPE2-based TMTpro quantification by the nPOP v2 approach (12) on a cellenONE instrument. Data were acquired in DDA mode on a Q-Exactive HF, and analysed using MaxQuant (31), with DART-ID rescoring (32), and downstream peptide-level modelling using scplainer (16), that fits linear models to the observed peptides avoiding imputation. After QC, 316 unfixed, 305 formaldehyde-fixed, 306 methanol-fixed, and 337 formaldehyde/methanol fixed cells were retained.

Unfixed and fixed cells, regardless of approach, separated the two cell lines along PC1 (Fig 2A-D). Separation was marginally cleaner for the FM approach, with silhouette scores of 0.64 for FM, 0.55 for U, 0.52 for F, and 0.56 for M. For panel B, the direction of PC1 is reversed compared to the other treatments; however, PC direction is arbitrary, and PC1 captures a similar fraction of explained variance to the other panels. Differentially abundant proteins between the two cell lines were largely preserved (Fig. 2E). In line with reporting standards for SCP (17), supplementary figures show peptide- and cell-based QC metrics, PCA coloured by batch and label, cell features, and peptide and protein sensitivity curves. These are shown for unfixed cells in Fig. S5-7, formaldehyde in Fig. S8-10, methanol in Fig. S11-13, and the combined formaldehyde-methanol approach in Fig. S14-16. Notably, when cell diameter is overlaid on the PCA, substructure is visible within the clusters representing each cell line that survives fixation, demonstrating that fixation preserves biologically important variation (Fig. S6G, S9G, S12G, S15G).

**Fig 2.**
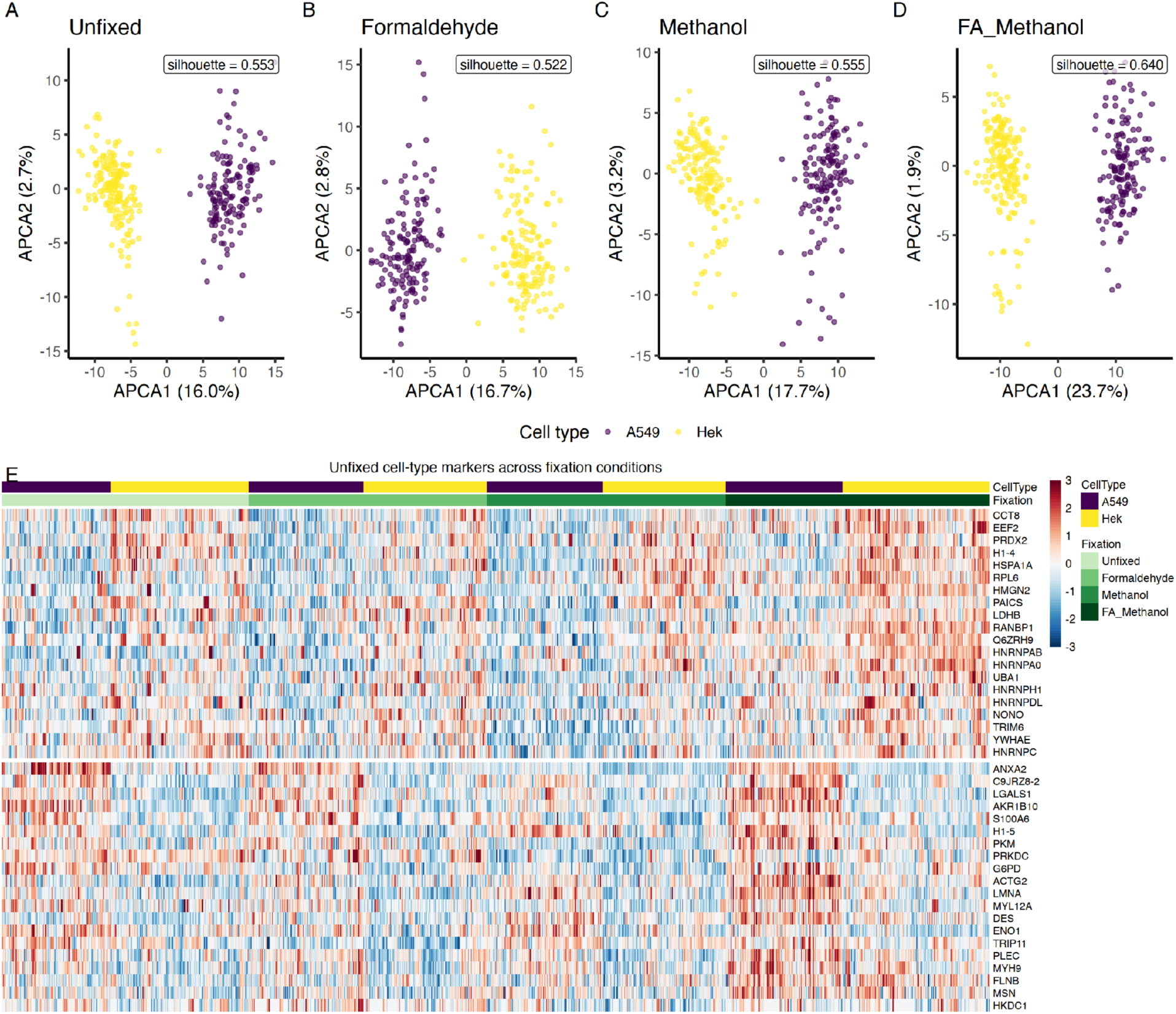
Single-cell proteomics of chemically fixed A549 and HEK-293T cells preserves cell type identity. Cells were unfixed (U) or fixed in formaldehyde (F), methanol (M) or sequential formaldehyde and methanol (FM) as per the bulk analyses. SCP samples were prepared by a SCoPE2/nPOP v2 TMT labelling approach on a cellenONE instrument, and analysed by DDA LC-MS/MS. PCA analysis of A) Unfixed, B) Formaldehyde, C) Methanol and D) Formaldehyde- and methanol-fixed cells is shown. E) Heatmap of the top 20 up- and down-regulated markers in unfixed cells, coloured as Z-scores across the four conditions.

In terms of quantitative performance, fixation appeared neutral to marginally beneficial (Fig. 3). Median peptide identifications per cell were 1,384 (U), 1,276 (F), 1,205 (M) and 1,398 (FM), and median protein identifications were 647, 654, 590 and 656, respectively. FM also gave marginally higher median reporter ion intensity and marginally lower CV than unfixed cells (Fig. 3C, D) and retained the pattern and identity of differentially expressed proteins (Fig. 3E, F). A key difference from the bulk analysis was apparent when shared protein identifications were analysed. Whereas in the bulk analysis almost all protein identifications were in common, at single-cell level, a substantial fraction of peptides were gained or lost upon fixation (Fig. 3G), and unlike the bulk analysis, there was no clear bias in terms of peptide intensity for those peptides retained or lost (Fig. 3H). Of 4,631 protein groups identified across the whole experiment, only 968 were common to all conditions (Fig. 3I). This is most likely attributable to stochastic peptide sampling close to the limit of detection. With hundreds of cells per condition, compartment analysis of proteins lost (Fig. 3J) and gained (Fig. 3K) upon fixation is statistically significant, whereas this was not the case for the bulk analysis. However, the observed pattern is identical to that seen for bulk analysis.

**Fig 3.**
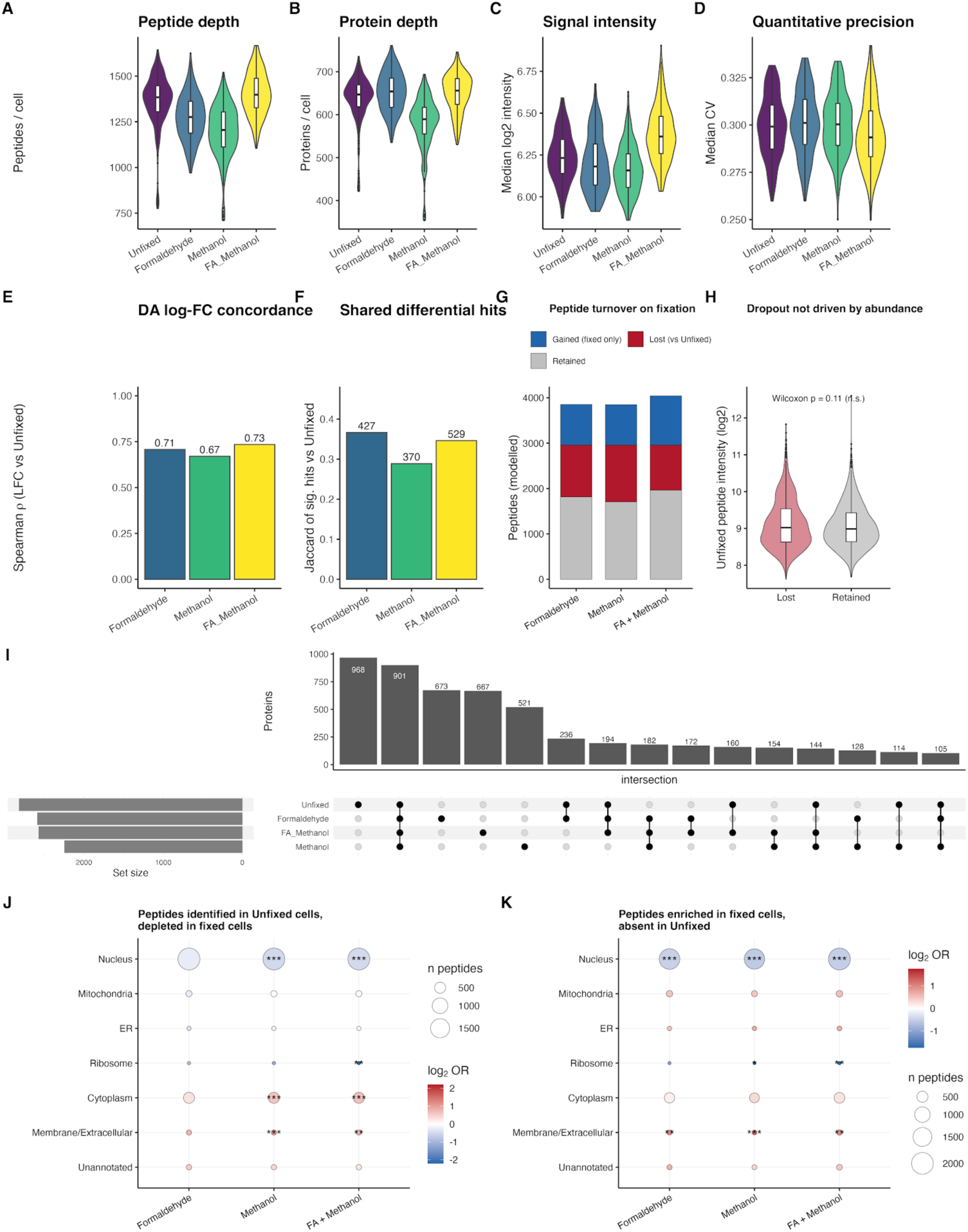
Quantitative impact of chemical fixation on SCP performance. Quantitative performance of chemical fixation on HEK-293T/A549 cell TMTpro-based SCP. A) Peptides, and B) proteins identified per cell. C) Median log_2_ reporter ion intensity per cell. D) Median CV per cells, based on proteins with >=2 unique peptides. E) Spearman correlation of A549 vs HEK-293T log_2_ fold-change vs unfixed cells. F) Jaccard index of significant hits vs. unfixed cells. G) proteins retained, lost or gained following fixation, and H) log_2_ peptide signal intensity for lost and retained peptides following fixation. I) UpSet plot of protein identifications across the four conditions. Subcellular compartment enrichment for proteins J) lost, and K) gained upon fixation. OR is the Fisher exact test odds ratio; asterisks denote p < 0.05(*), <0.01(**) and <0.001(***).

The fraction of peptides identified from ordered regions of the proteome using AlphaFold Plddt >70 as a surrogate showed a minor drop from 0.721 in unfixed cells to 0.685 (F), 0.678 (M) and 0.673 (FM), respectively, reaching significance for M and FM (Fig. S17D). No significant impact on the ASA of identified peptides was observed (Fig. S17A-C). For the bulk data, no significant impact on the fraction of peptides from histone proteins was observed, though a small increase under methanol conditions did not reach significance (Fig. S17E). As previously described, fixation did not affect the gross distribution of identified peptides across subcellular compartments (Fig. S17F). Taken together with the bulk data, these analyses point to variation resulting from stochastic sampling of proteins near the limit of detection, rather than a gross impact on the proteome as a whole.

### The combined FM fixation method completely inactivates HCoV-229E and MNV

While the above results showed that all three fixation approaches can yield high-quality single-cell proteomics data, we needed to determine whether the chosen fixation conditions were sufficient to inactivate samples containing viral pathogens. We used two model systems: HCoV-229E), an enveloped HG2 pathogen and one of the causal agents behind the common cold, and MNV, a non-enveloped virus used as a model for human norovirus infection. We chose both non-enveloped and enveloped models as these have differing sensitivities to common methods of inactivation, with non-enveloped viruses typically being more resistant to inactivation and enveloped viruses showing higher susceptibility to solvent-based approaches (41). A fixation method capable of inactivating both of these pathogens would therefore show greater potential for generalisability than one tested on either model alone. We employed a blind-passage approach, ensuring any replication-competent virus surviving fixation had the opportunity to amplify to detectable levels. This was deliberately more stringent than solely measuring residual titre immediately post-fixation, which cannot distinguish complete inactivation from a reduction in titre below the limits of detection. Cells were infected with the indicated virus for 24 h at an MOI of 1, left unfixed or fixed as indicated, and then washed 3x with PBS to remove residual fixative. The fixed cells were then co-cultured with unfixed permissive cell monolayers (p0). After 3 days, cultures were freeze-thawed, and supernatants were sequentially passaged in this manner once (p1) or twice (p2) more. Supernatant from each stage was titrated by TCID_50_ assay.

As shown in **Fig. 4**, in the absence of fixation, unfixed cells yielded titres in the 10^6^-10^7^ TCID_50_/mL range for MNV, and 10^5^-10^6^ TCID_50_/mL range for HCoV-229E. Fixation with formaldehyde reduced both MNV and HCoV-229E titres to below detectable limits at p0, however, low-level virus was detectable at p1 for HCoV-229E and p2 for MNV, showing incomplete inactivation. Methanol fixation failed to reduce MNV titres below detectable levels, with residual infectivity at p0, and subsequent increases in titres with blind passage at p1 and p2 approached those observed in unfixed cells. Methanol fixation of the enveloped virus HCoV-229E was more successful, with no detectable virus at p0; however, low levels of virus just above the limits of detection were observed after blind passage at p1 and p2. The combined FM fixation approach was the only fixation method that reduced viral infectivity for both MNV and HCoV-229E to below detectable levels, with no subsequent detection of infectious virus at p1 or p2 in any replicate. We concluded that FM was the fixation approach to take forward for SCP of either of these pathogens from a pathogen inactivation standpoint, but that it performed marginally better for SCP in the earlier two cell line model. So with these specific model systems, both criteria align.

**Figure 4.**
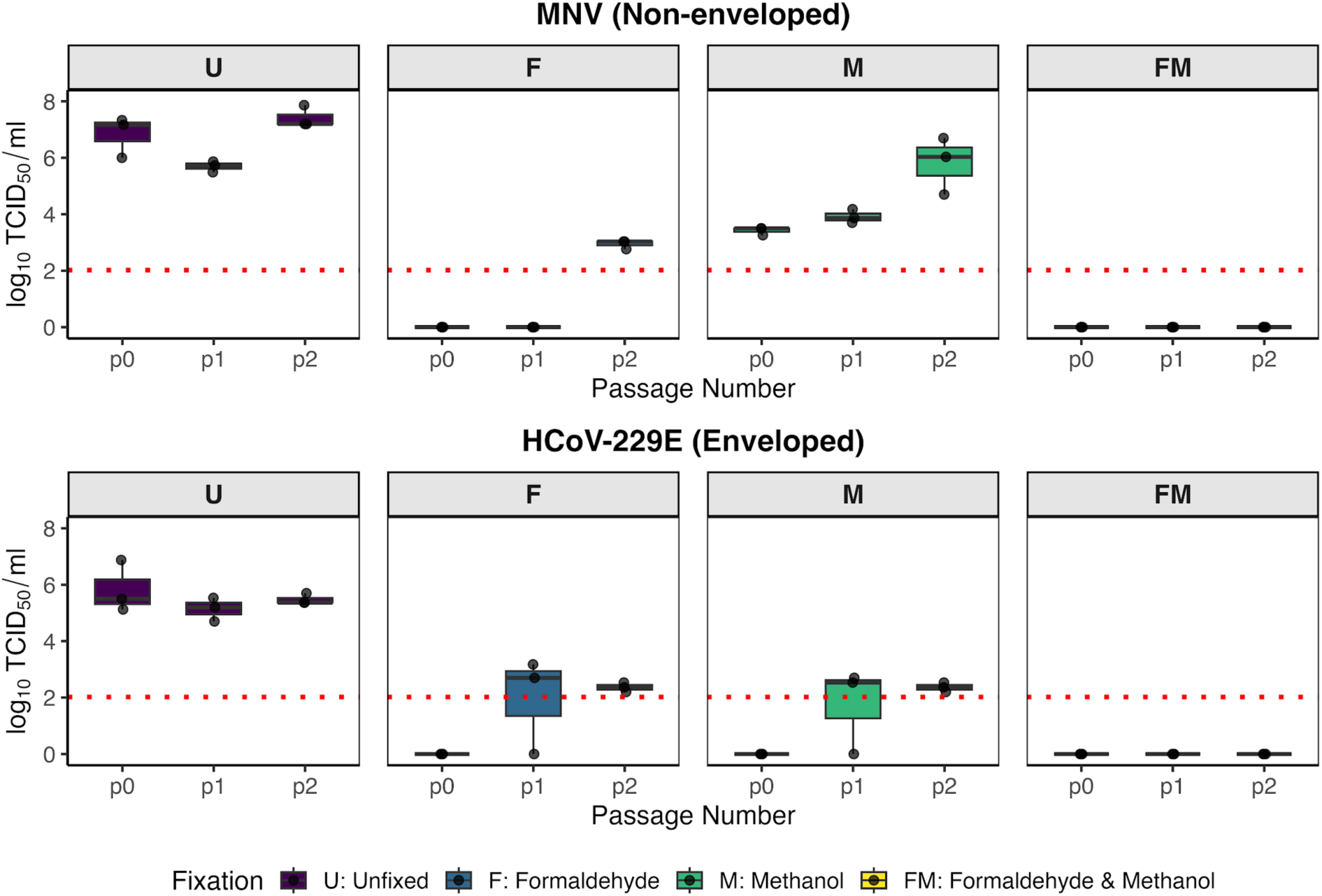
Viral infectivity under different fixation conditions. Two viruses representing non-enveloped (MNV) and enveloped viruses (HCoV-229E) were assessed for how much residual infectivity remained under different fixation conditions. After infection, infected cells were fixed, the cells were washed in PBS, and then the fixed infected cells were incubated with unfixed monolayers of permissive cells. These were harvested at 72 h post-infection (p0) and also following one (p1) or two (p2) rounds of blind passage. The limit of detection is indicated by a dotted red line. N=3 biological replicates.

### Single-cell proteomics resolves infection heterogeneity and reveals a pseudotime trajectory of HCoV-229E infection

Lastly, we applied the formaldehyde-methanol fixation approach to our intended use case: single-cell proteomics of viral infection. Huh7 cells were infected with HCoV-229E at MOI 1 for 20 h, conditions we selected based on immunofluorescence microscopy to achieve approximately 60% infection at harvest. These cells were then fixed and processed as above, alongside a mock-infected plate. This system represents a deliberately challenging test case. Coronaviruses have evolved extensive mechanisms to suppress and evade the innate immune response, and Huh7 cells are further compromised in their innate immune response, minimising host responses to infection. We performed a paired bulk DIA experiment on this system (Fig. S18), quantifying 6,489 proteins; of the 630 differentially abundant proteins (adjusted p < 0.05 and log2 fold-change +/- 0.5), the five detected viral proteins represented the largest fold changes. While many host proteins changed in this bulk sample, the changes were very modest, with a median log_2_ fold change of 0.67, including 146 interferon-stimulated and immune-related proteins. Single-cell resolution was therefore not applied to a large population-level signal, as is typical for distinct cell lines or types investigated by single-cell proteomics.

SCP was performed by SCoPE2/nPOP v2 on a cellenONE instrument, with TMTpro labelling and analysed as described for the two cell line model above. After standard SCP quality control, we retained 1070 cells (849 from the infected sample and 221 mock) across 106 mass spectrometry runs and quantified 9,152 peptides from 3,221 proteins. The quality control and reporting metrics are given in Fig. S19-21. Mock and infected cells separated along PC1 in the modelled data (Fig. 5). The first two principal components explained only a small fraction of the variance, as expected from the bulk result, but still revealed informative structure. Mock and infected cells did not form discrete populations, but rather formed a continuous gradient along which viral proteins accumulated. Multiple viral proteins were quantified, including the nucleocapsid (N), spike (S), membrane (M), and ORF1 polyprotein, as well as the ns4a accessory protein.

**Fig 5.**
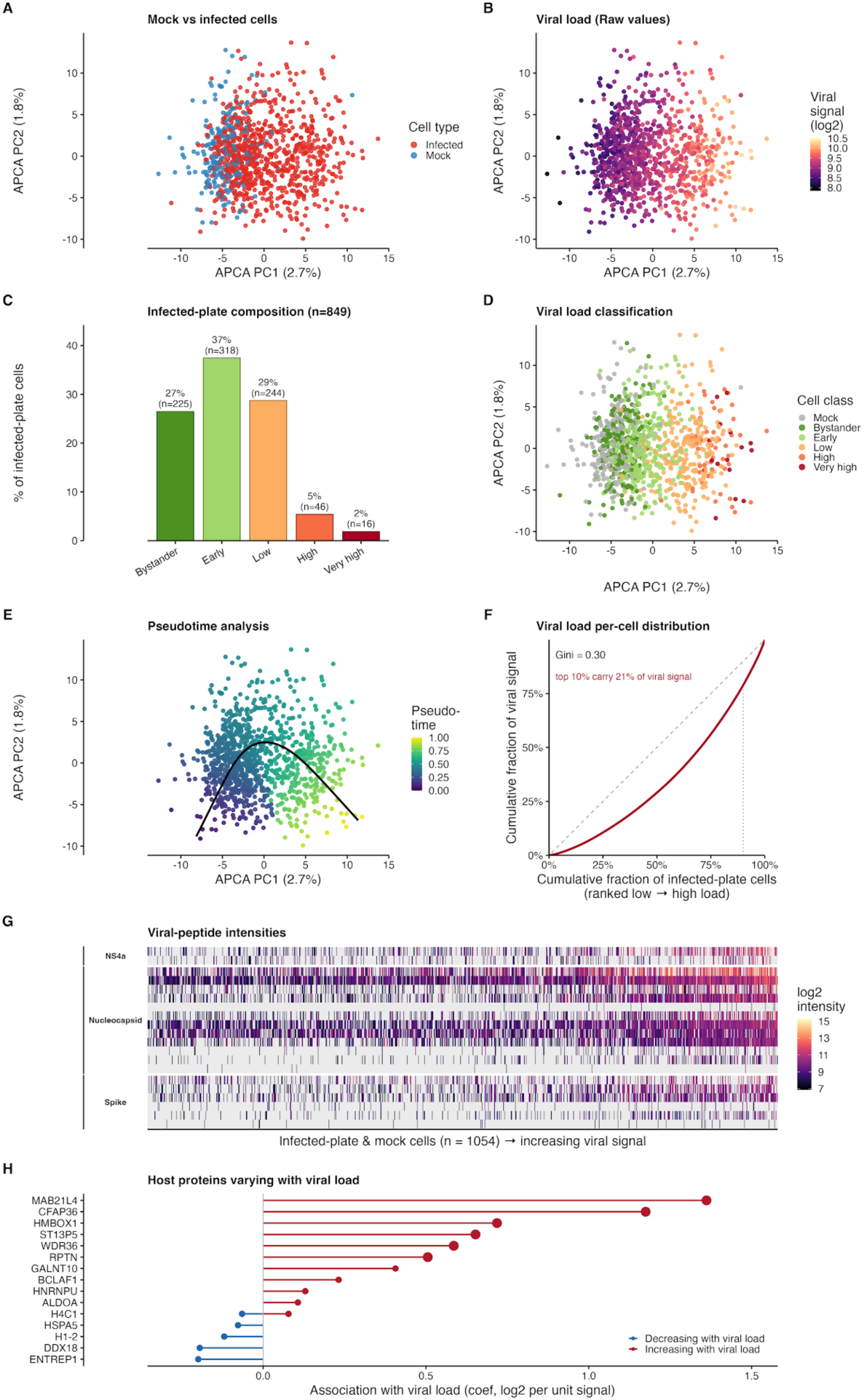
SCP of HCoV-229E infection. SCP of HCoV-229E-infected Huh7 cells resolves a graded distribution of viral protein load. Cells were infected at an MOI of 1 for 20 h or mock-infected, fixed with sequential formaldehyde and methanol, and analysed by SCP. 1070 cells passed QC. APCA coloured by A) sample of origin (mock or infected plate), B) summed viral protein signal per cell, C) cell class composition of the infected plate, classified relative to the mock population, D) APCA coloured by cell class, E) APCA coloured by pseudotime. F) Gini inequality of viral load within the infected population. G) Heatmap of viral peptide intensities, for those with the highest signal-to-noise relative to the mock. H) Host peptides significantly associated with viral load (adjusted p < 0.05) coloured by direction of association.

Coronaviruses express their genes from a nested set of subgenomic mRNAs, with transcripts encoding proteins nearer the 3’ end of the genome produced at higher levels than those nearer the 5’ end of the genome. The viral peptides and proteins identified matched this pattern, allowing for the lower detectability of transmembrane proteins: N gave the most peptides and sequence coverage, followed by S, with fewer peptides for the transmembrane M protein, consistent with many trypsin-based proteomics studies that fail to identify the transmembrane envelope (E) protein (6, 42). A single peptide was identified for the ORF1ab polyprotein, albeit detected reproducibly over 56 cells. Of these, not all yielded high s/n over the mock, so we focused our analysis on N, S, and ns4a (Fig. 5G). We observed this same rank order 1in the paired bulk DIA experiment (Fig. S18), indicating that the SCP measurements can reproduce the known viral gene expression hierarchy.

Overlaying summed viral peptide intensity on the PCA demonstrates that viral protein load, while detectable in most cells from the infected sample, was distributed unevenly in a graded manner. The top 10% of cells from the infected sample accounted for 21% of the total viral signal, and the top 25% for 44% of the signal (Fig. 5F). To further investigate this distribution, we classified cells by reference to the mock-infected distribution acquired in the same TMTpro plexes, allowing us to set a floor on apparent viral signal deriving from reporter-ion co-isolation. Cells from the infected sample with viral signal falling below the 95^th^ percentile of the mock distribution were classed as bystanders (225 cells, 26.5% of the infected plate), and the remainder partitioned into early (318, 37.5%), low (244, 28.7%), high (46, 5.4%) and very high (16, 1.9%) classes (Fig. 5C/D). Approximately 74% of cells from the infected sample therefore had detectable viral signal over the bystander threshold. Fitting a principal curve-based pseudotime to the data showed high correlation with viral protein load (Spearman rho = 0.87, Fig. 5E).

Lastly, we sought to investigate which proteins co-vary with per-cell viral load. By modelling peptide-level abundance against binned viral load categories, we identified 15 proteins (16 peptides): 11 increasing and 5 decreasing (Fig. 5H), with one protein (Histone H4) showing peptides that changed in both directions. MAB21L4 and CFAP36 both showed large log2 increases in their abundance and p-values (log2 of 1.36 and 1.17, respectively) with increasing viral load. Four others showed moderate increases in abundance (HMBOX1, ST13P5, WDR36, and RPTN), while the remaining hits were small in magnitude. Proteins showing decreased abundance include HSPA5, Histone H1.2, DDX18 and ENTREP1. None of the above hits was found to be differentially regulated in the paired bulk proteomics experiment. This is the expected consequence of population averaging: an effect confined to the small fraction of cells carrying high viral load is diluted by approximately one order of magnitude in bulk lysate, which for effects of this size would place them below the detection threshold of the bulk experiment. Neither of the two largest fold-change hits, MAB21L4 or CFAP36, has a previously described role in coronavirus replication, and these hits should be seen as hypotheses rather than established biology, awaiting further validation.

## Discussion

In this work, we perform, to our knowledge, the first application of single-cell proteomics by LC-MS/MS to the study of viral infection: HCoV-229E infection of Huh7 cells. To date, single-cell virology has been the province of transcriptomics and antibody-based or reporter-virus measurements, which are limited to at most tens of preselected protein targets of interest rather than a proteome-wide measurement suitable for proteome-wide analyses and discovery. Applying SCP to this model system, we resolved the distribution of viral protein load across single infected cells, and identified host proteins co-varying with viral protein load that were invisible in matched bulk proteome measurements.

Previously, single-cell proteomics on infectious samples has been challenging, not because of sensitivity, but because of sample handling and biosafety considerations: most workflows operate on live cells, in instrumentation not designed for biological containment. Here we show that chemical fixation resolves this problem, enabling single-cell virology at the protein level, and that the choice of fixative should be considered through the lens of both proteome quality and pathogen inactivation. In our work, we demonstrated that sequential formaldehyde-methanol fixation preserved single-cell data quality and was the only fixation approach that eliminated recoverable infectivity in both an enveloped and a non-enveloped model system.

Our observation that fixation is compatible with proteomics (and single-cell proteomics) is consistent with recent work from others. Short formaldehyde fixation has been shown to preserve proteome state and drug-response signatures (23); mild formaldehyde fixation can serve to pause biology in high-throughput single-cell workflows (22–25), and fixed cells and tissues have been shown to yield informative proteomes with either retained or reversed crosslinks. The combined formaldehyde and methanol workflow we have applied here was previously applied to cell cycle analysis with low cell numbers (20). Our results both agree with and extend these prior findings. First, we paired our comparisons across both bulk and single-cell data, so we can separate the impact of chemical fixation from that of measurement depth. Second, we show at both scales that formaldehyde-methanol fixation appears to marginally improve data quality, an effect that may be due to methanol permeabilisation of the plasma membrane and protein precipitation in situ, potentially improving protease access. There are minor costs to fixation: we observe fixation-related adducts on 1.8-2.4% of PSMs, focused on histidine and peptide N-termini. Including these in database searches would represent a minor search space penalty. We observed some changes in the annotated cellular compartments of proteins identified in fixed samples, though the pattern was consistent: the same compartments showed proteins gained and lost upon fixation, which we attribute to stochastic sampling near the limit of detection. In contrast to prior reports (22, 23), we did not see a bias against detecting histone peptides; these represented a similar fraction of overall identified PSMs, regardless of fixation condition. This may reflect minor differences in fixation protocol or conditions.

The viral inactivation results carry a useful message: both single treatments reduced titres below the level of detection for at least one virus, but were incompletely inactivating, with infectious virus reappearing after one or two blind passages. For more hazardous agents, a more stringent measure of inactivation is preferable, with blind passage distinguishing these outcomes. Overall, the two viruses behaved differently, but in line with expectations based on their enveloped or non-enveloped natures. Methanol was far more effective against the enveloped HCoV-229E than the non-enveloped MNV, consistent with the expected susceptibility of lipid envelopes to solvent disruption and MNV’s well-documented resistance to such inactivation measures. That the combined formaldehyde and methanol fixation approach worked for both suggests this approach is generalisable to other viruses; however, any laboratory adopting this workflow for a new agent should validate it under their own conditions.

HCoV-229E infection of Huh7 cells was chosen as a stringent test of SCP capabilities. Coronaviruses suppress the innate immune response, and Huh7 cells are further compromised in this regard. This is reflected in the bulk analysis, where infection results in a highly attenuated immune response; an interferon response is present but highly compressed, with very small fold changes, especially compared with strongly inflammatory coronaviruses. Against this background, SCP analysis identified proteomic signals that were not apparent from bulk data. Viral protein expression formed a continuous gradient rather than a bimodal split, with the top 10% of infected cells carrying about 20% of the total viral protein signal. The Gini coefficient of 0.31 for viral load distribution within the infected population is consistent with modest inequality, where 0 represents equal viral load in every cell, and 1 represents maximum inequality, with a single cell carrying the entire viral load. This may underestimate inequality due to ratio compression and matches, but it is modest compared with transcriptomics-based measurements of single-cell viral load. Alternatively, this could reflect reduced inequality in viral load between cells at the protein level due to improved copy-number sampling for proteins over transcript-based measurements, or ratio compression due to the multiplexed measurements used here. We judge it likely that both processes contribute. Ideally, testing this requires transcript and protein measurements from the same single cells, and methods are emerging that will permit this analysis in the future (43, 44). The data were consistent with a single unbranched infection trajectory in this system. Whether the diverging trajectories reported at the transcript level for herpesviruses and other agents would appear at the protein level in a system with intact innate immune signalling remains an open but testable question for future studies.

This distribution of viral protein expression across cells is consistent with what single-cell transcriptomics has established for other viruses, with orders-of-magnitude variation in viral protein expression between cells exposed to virus at the same time, with a minority of cells accounting for a majority of viral output. The observed viral proteins and their abundance followed what was predicted based on coronavirus transcription of nested subgenomic mRNAs: those closer to the 3’ end of the genomic RNA, such as nucleocapsid, had higher peptide coverage and intensities, and we observed diminishing coverage in terms of peptides detected and their observed abundance for proteins encoded towards the 5’ end of the coronavirus genome. We recapitulated this order in the paired bulk DIA data, and this consistency with paired measurements and known coronavirus biology is important for a first application of SCP to viral biology.

The SCP data identified proteins that increased strongly with per-cell viral load: MAB21L4 and CFAP36. Neither were differentially abundant in the paired bulk experiment, which is expected based on population averaging rather than a discrepancy: this effect is confined to the minority of cells carrying high viral load and would be diluted by approximately 10-fold in the bulk measurements. Neither protein has a previously described role in coronavirus replication. MAB21L4 has largely unknown function, and CFAP36 is associated with cilia and flagella. As we have not performed orthogonal validation, their association with viral load currently represents a hypothesis rather than validated biology. Overall, 16 significant host peptides were identified, and a system with an intact interferon response would be expected to yield significantly more hits.

Our study has several limitations. This work used two adherent cell lines (HEK-293T and A549) for the initial characterisation, and a further adherent cell line (Huh7) for the viral infection component. Primary cells, suspension cells, or tissue may respond differently to fixation, and tissue dissociation in particular may introduce additional artefacts associated with the dissociation process. We limited our viral inactivation validation to two model viruses, and this will need validation for additional agents. The HCoV-229E viral model used for SCP represents a highly simplified system that lacks an efficient immune response, and primary cells or organoids will be needed to capture more relevant biology or immune-mediated divergence in cell fates upon viral infection. Similarly, we used a single MOI and single timepoint, whereas a time course would be required to distinguish true infection kinetics from pseudotime trajectories. On a proteome level, measurement depth reflects acquisition on a Q-Exactive HF, yielding a median of ∼1300 peptides and 650 proteins per cell; the latest generation of instruments such as the Astral Zoom or timsTOF AIF would be expected to increase these numbers substantially (45–47) and offer improved power to detect host responses. Finally, in a multiplexed TMT-based workflow with MS2-based acquisition, ratio compression reduces observed fold changes and sets a floor on the apparent viral signal in uninfected cells. Label-free acquisition may be beneficial, albeit at the cost of throughput, especially for viral proteins with a large dynamic range and high levels in a mixed mock/infected cell carrier for multiplexed experiments.

To conclude, fixation makes single-cell proteomics of infectious samples viable, opening the applicability of this approach to a much wider range of laboratories and scientific questions than previously. Beyond applications in virology, decoupling cell harvest from sample preparation lowers the practical barrier to SCP, and whilst SCP is rapidly expanding, it is still routinely performed in only a handful of laboratories globally. We showed that multiple fixation methods are compatible with quantitative SCP, but validating that these methods successfully inactivate a pathogen of interest is vital. In our study, only one fixation approach met these criteria, a combined formaldehyde and methanol fixation method previously published under the name ‘in cell digestion’. By applying this workflow to HCoV-229E-infected cells, we resolved a continuous gradient of viral protein load across infected single cells and identified host proteins co-varying with protein load that were invisible in bulk proteomics data. Our study, and the fixation and validation methods it includes, offer a template for future studies of viral pathogens at the single-cell level.

## Acknowledgements

Research in EE’s lab is funded by an Academy of Medical Sciences Springboard Award (SBF006\1008) supported by the British Heart Foundation, Diabetes UK, the Global Challenges Research Fund, the Government Department for Business, Energy and Industrial Strategy and the Wellcome Trust. A Medical Research Council NIRG [MR/X000885/1], and a Wellcome Trust Career Development Award [227831/Z/23/Z]. LXN and SH received Tandem Mass Tag Research Awards (2022, 2023) from Thermo Fisher Scientific in support of their research. We thank Prof Andrew D. Davidson (University of Bristol) for the kind gift of the Huh7 cell line as well as HCoV-229E. Markella Loi (University of Liverpool) is thanked for her comments on the draft manuscript.

## Supplementary data

**Fig S1.**
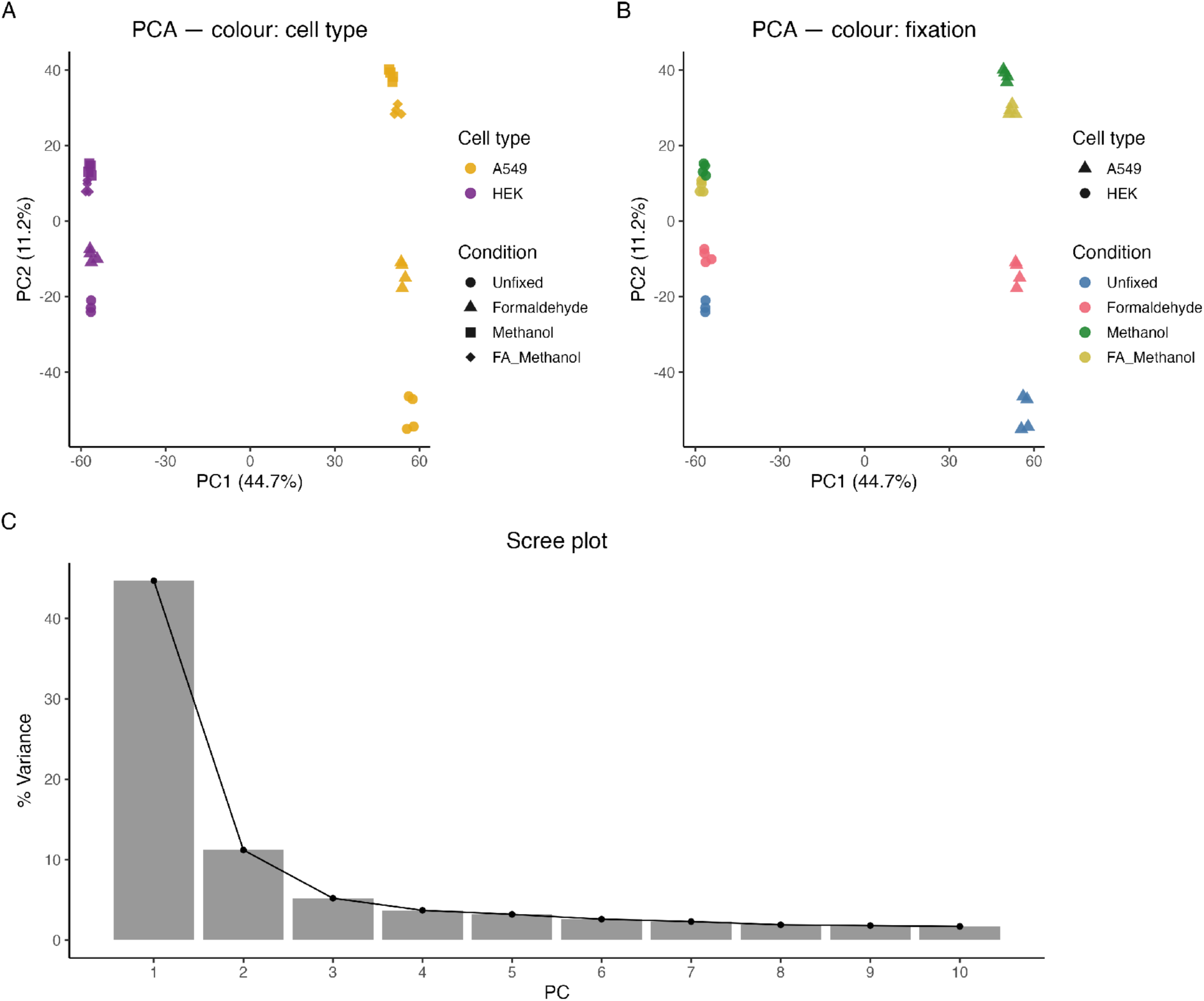
Bulk Fixation (HEK/A549) Quality Control – Cell lines separate by PCA, whether unfixed or fixed. PCA coloured by A) Cell type or B) fixation shows that PCA separates samples by cell line, with PC2 showing some separation by fixation method. Both cell lines form clear clusters. n=4, except for unfixed HEK cells where n=3. C) Scree plot shows that PCs 1 and 2 explain the majority of variance in the data.

**Fig S2.**
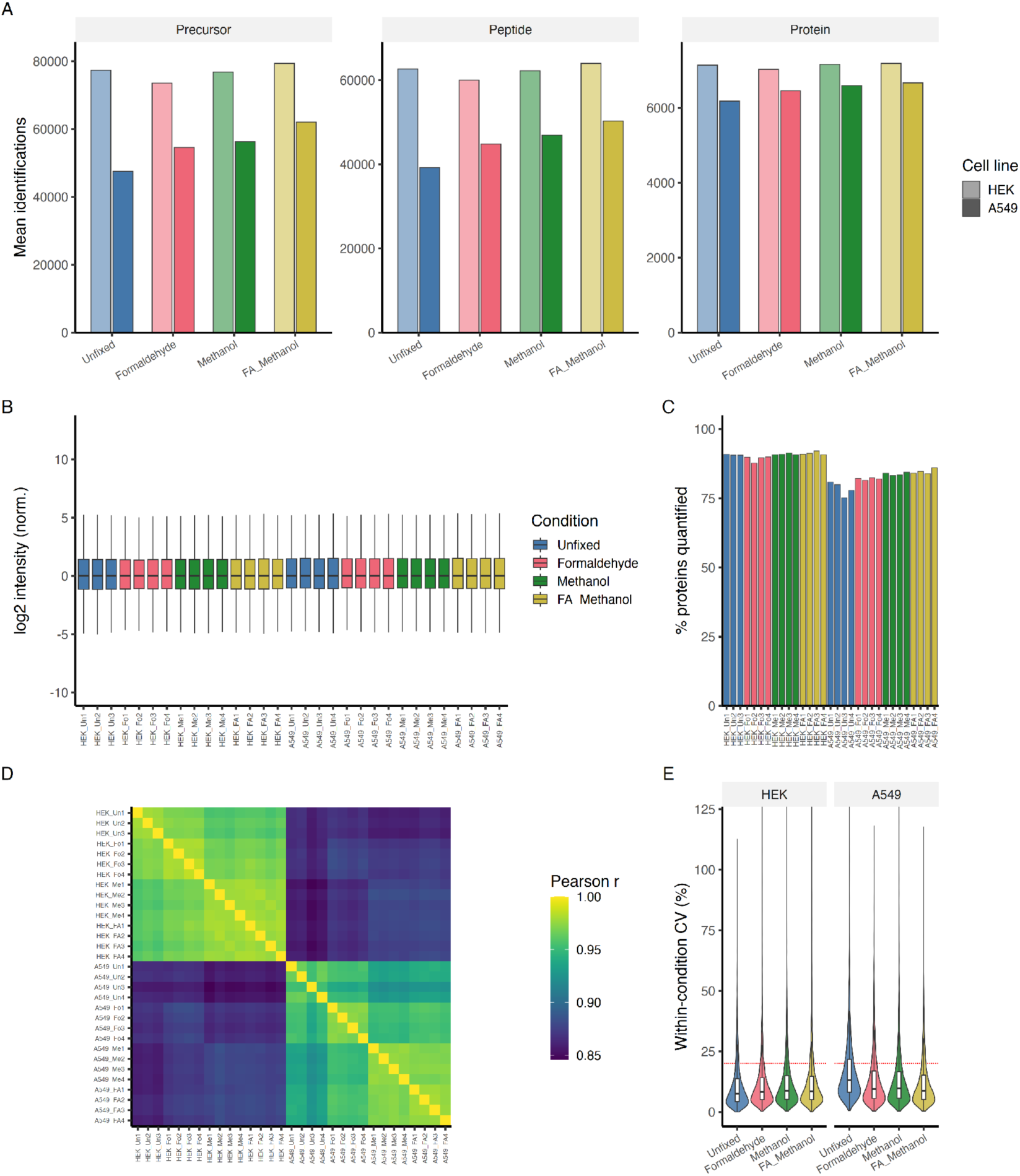
Bulk Fixation (HEK/A549( Quality Control - Identifications and correlations between cell types are preserved under different fixation conditions. A) Unfixed and fixed cells give comparable identifications at PSM, Peptide and Protein levels. B) Post-normalisation, distributions are equivalent. C) The fraction of proteins quantified remains consistent within cell types. D) Cell lines show high correlation by cell line, rather than by fixation condition. E) Quantification within conditions shows a low coefficient of variation at protein level.

**Fig S3.**
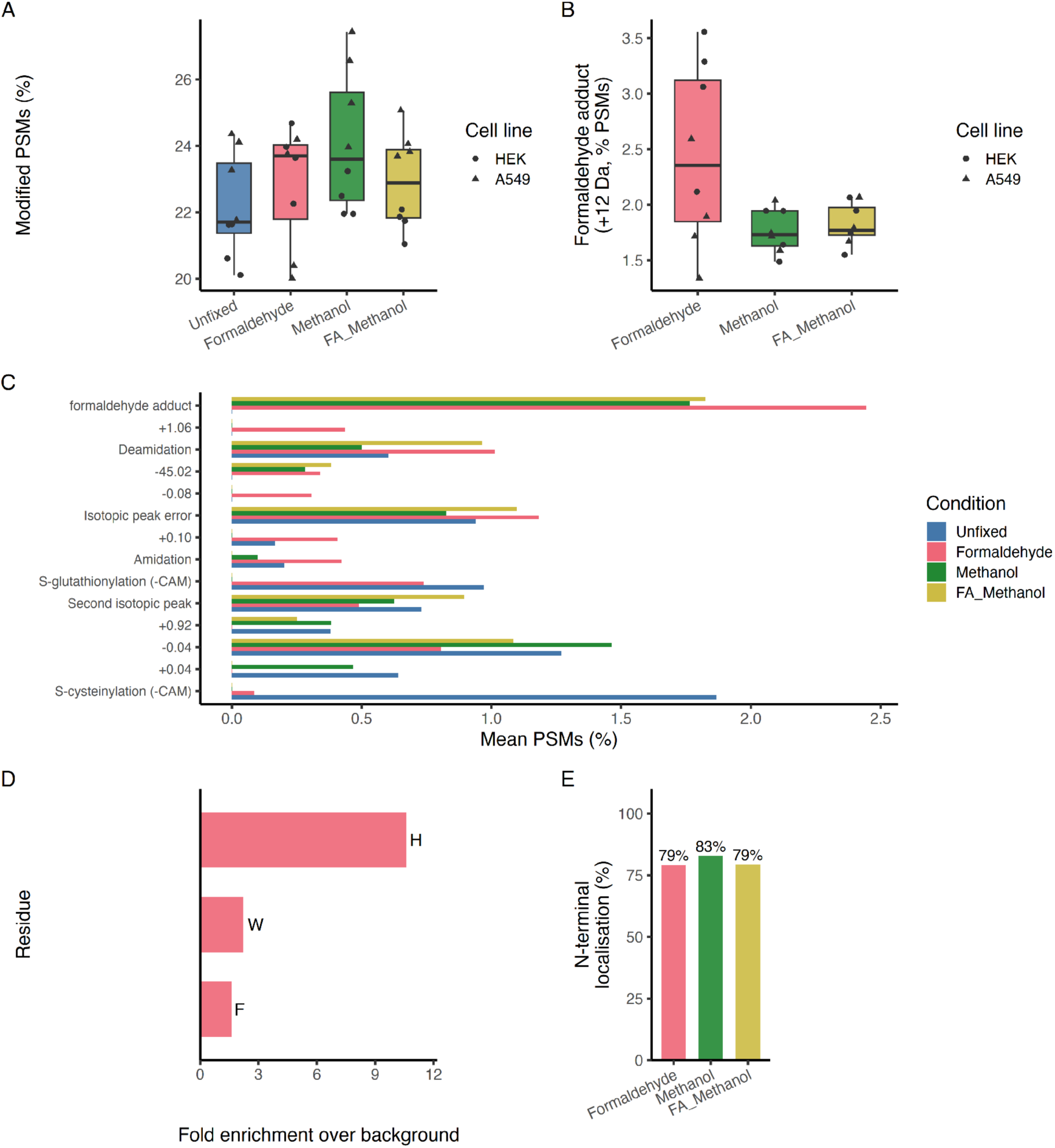
Formaldehyde-based modifications can be observed at a low level following sample fixation. A) Fraction of PSMs with any modification in unfixed or fixed datasets. B) fraction of PSMs bearing formaldehyde adducts (+12 Da) in fixed datasets. C) Fractions of PSMs with modifications identified from an open search of the data. D) Amino acid residues showing enrichment for the +12 Da adduct in the formaldehyde-fixed sample. E) Fraction of +12 Da adducts that localise to the peptide N-terminus.

**Fig S4.**
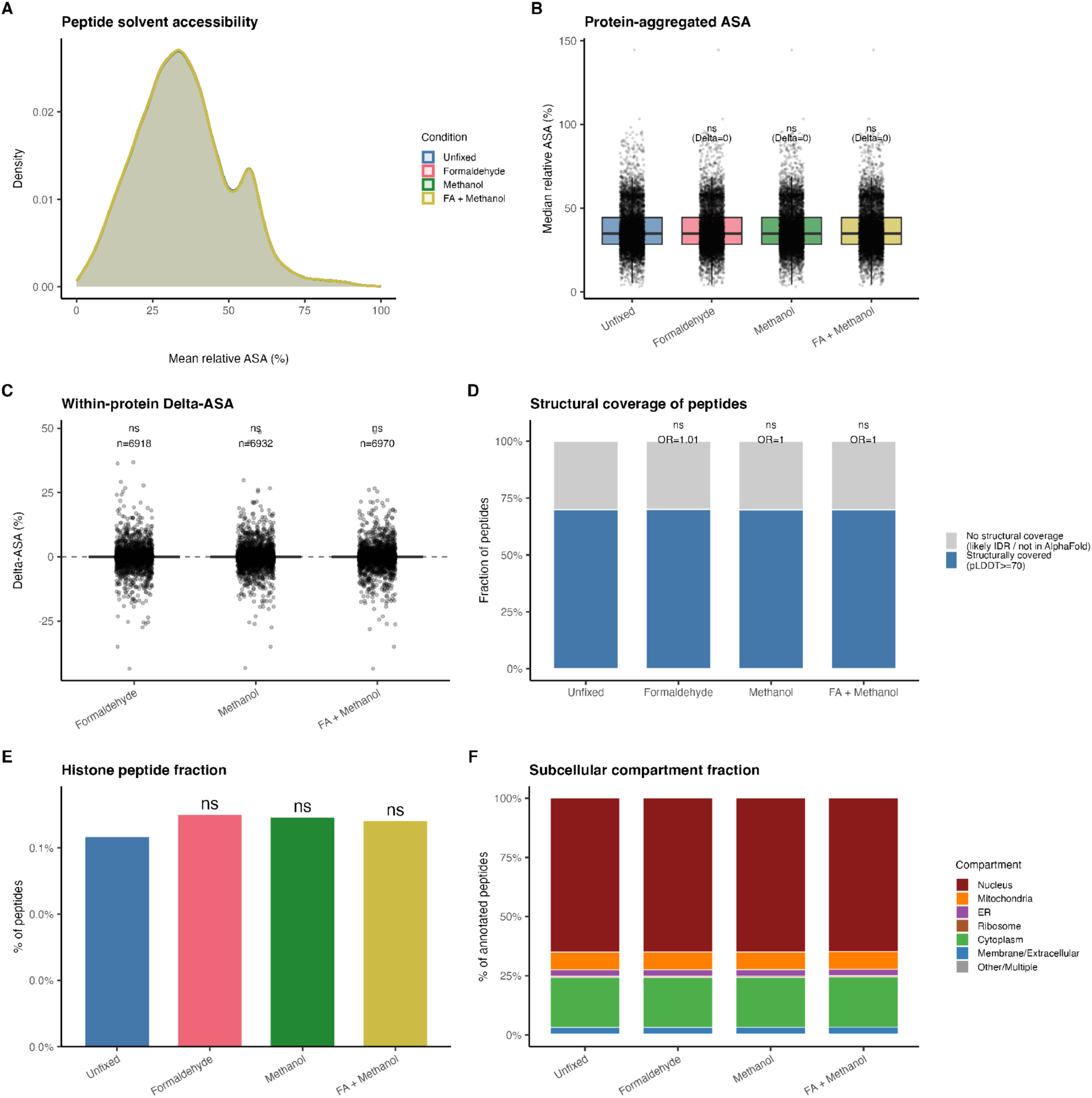
Fixation does not introduce significant structural or compositional bias in identified peptides in bulk samples. A) Distribution of mean relative solvent accessibility for identified peptides derived from AlphaFold structures. B) Per-protein aggregated mean solvent accessibility. C) Per-protein changes in mean solvent accessibility for identified proteins from fixed samples, relative to the unfixed samples. D) Fraction of peptides falling within structured regions of a protein, where pLDDT >=70 is used as a proxy for structure. E) Fraction of peptides derived from histones – a class previously described as sensitive to fixation. F) Fraction of identified peptides that are annotated as derived from proteins corresponding to different subcellular compartments. Panels B and C use paired Wilcoxon tests, and panels D and E use Fisher exact test with Benjamini-Hochberg correction.

**Fig S5.**
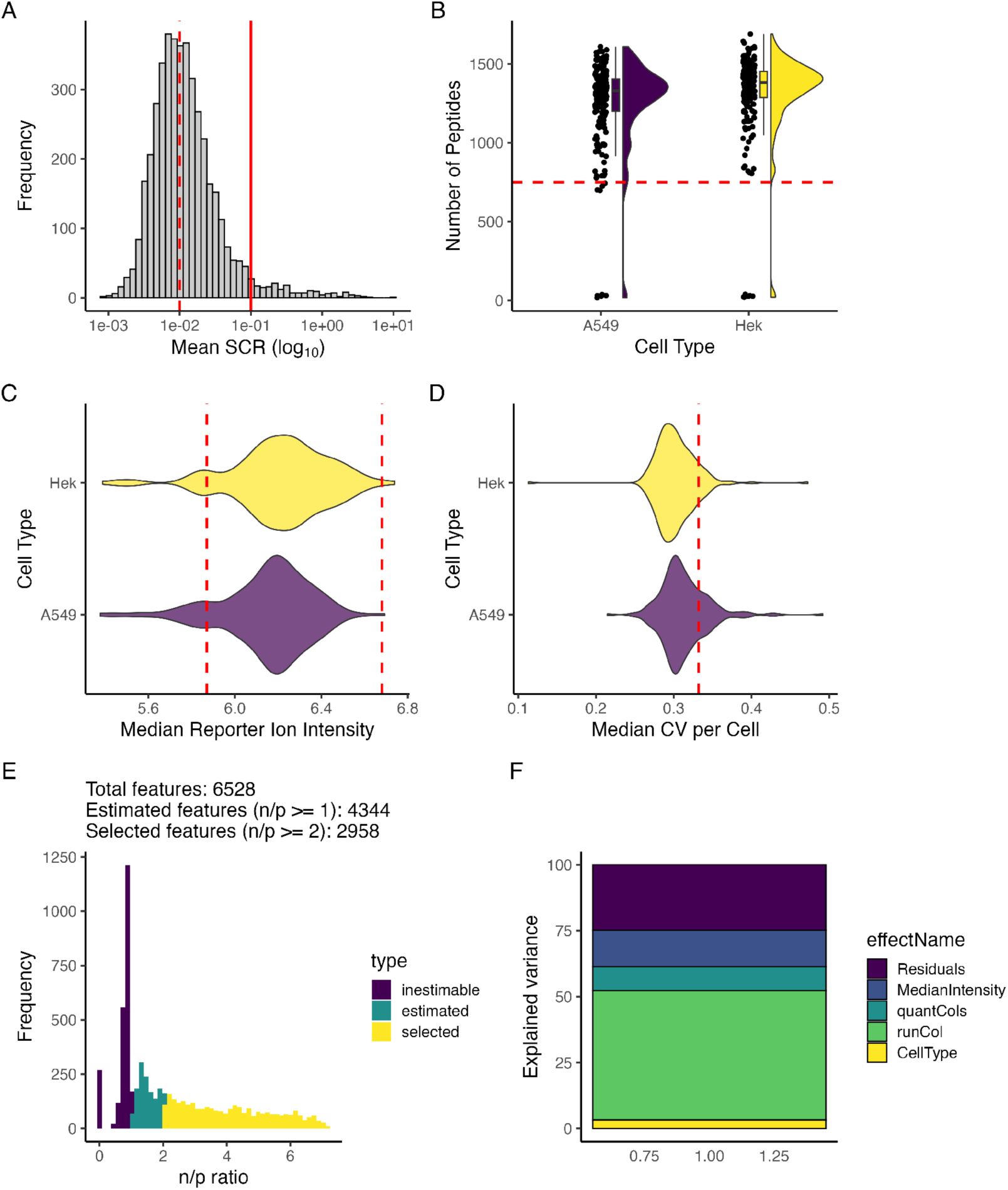
HEK/A549 SCP Reporting (Unfixed): Data filtering and selection for scplainer-based modelling. A) Mean single-cell to carrier ratio. B) The number of identified peptides per cell. C) Median reporter ion intensity. D) Median CV per cell, calculated from proteins with at least 3 identified peptides. E) n/p ratio for peptide features after filtering. A n/p ratio of >= 2 was used to select features for quantification. F) The fraction of variance explained by each of the named effects described in the model. Dashed red lines indicate cutoffs used to filter the data.

**Fig S6.**
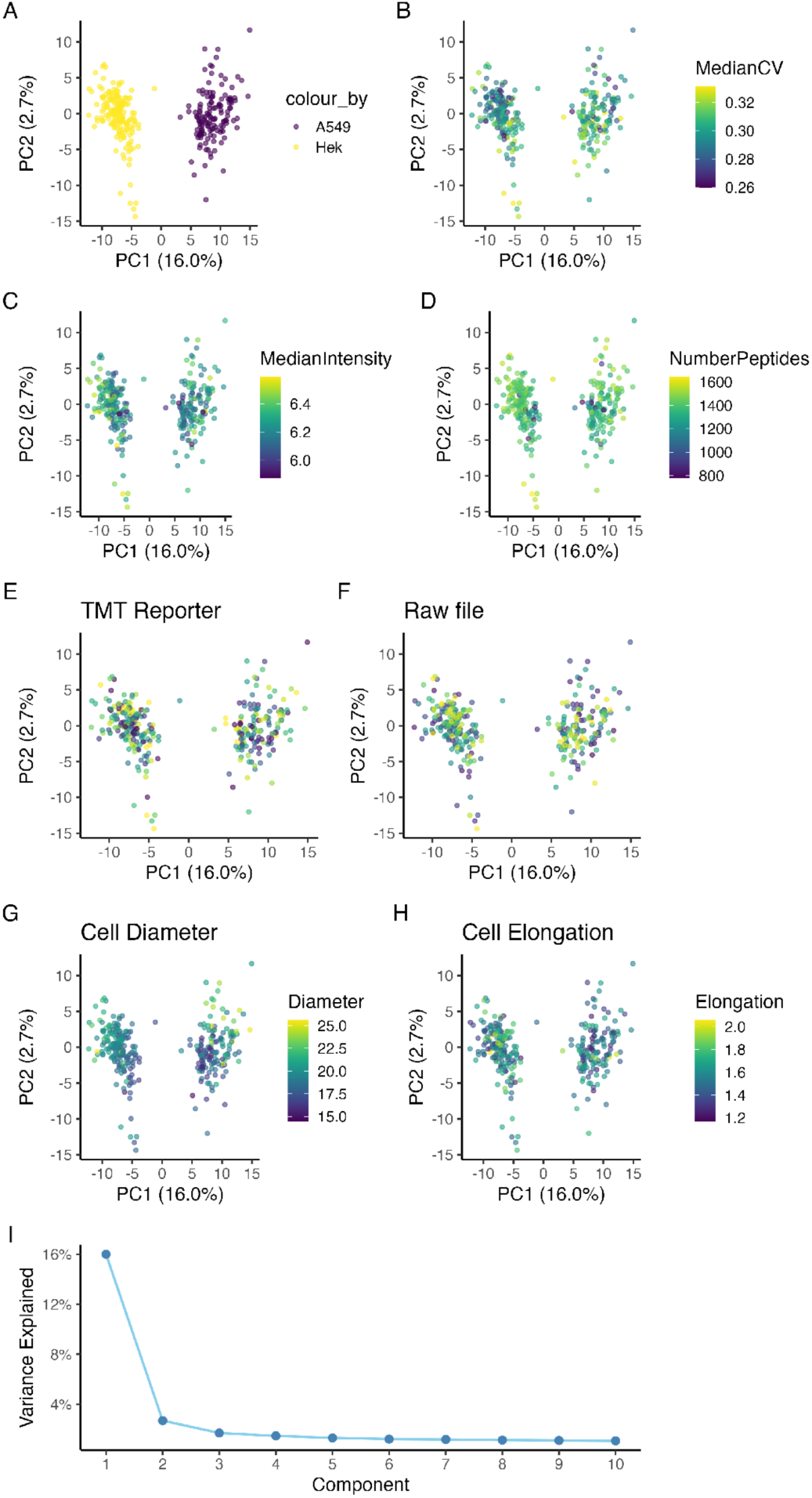
HEK/A549 SCP Reporting (Unfixed): PCA analysis. PCA was applied to evaluate dataset quality and structure based on A) Cell type, B) Median CV per cell, C) Median Intensity of peptides per cell, D) Number of Peptides identified per cell, E) The TMT reporter used for individual cells (128C-135N), F) The raw file/LC-MS/MS run, G) Cell diameter from cellenONE metadata, H) Cell elongation from cellenONE metadata. I) A scree plot showing the fraction of variance explained by each of the first ten principal components.

**Fig S7.**
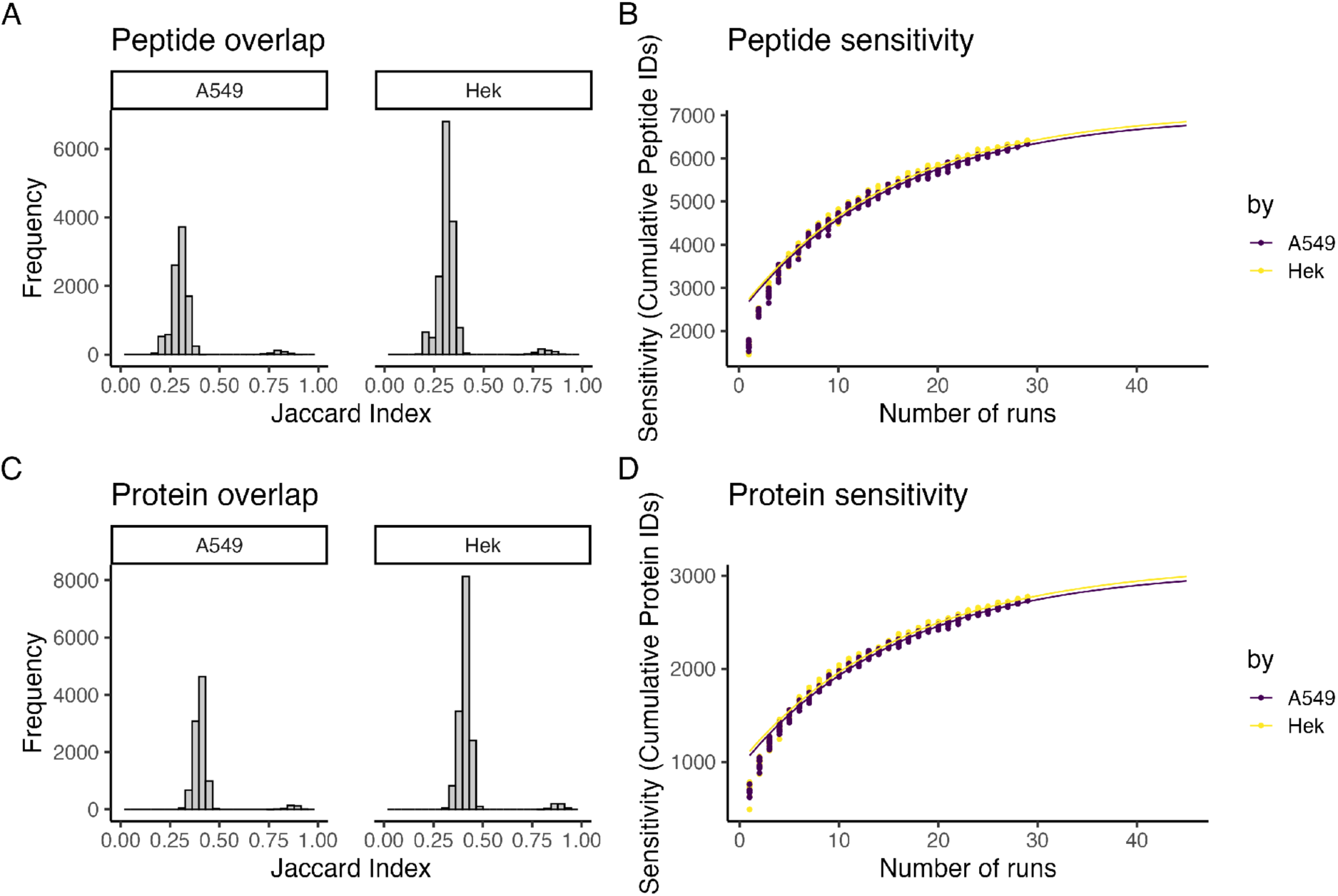
HEK/A549 SCP Reporting (Unfixed): Peptide and protein sensitivity and completeness. A) Distribution of pairwise Jaccard indices of peptide identifications between cells, split by cell type. B) Cumulative peptide identifications as a function of the number of runs included, with a fitted saturation curve. C) Pairwise Jaccard indices of protein identifications. D) Cumulative protein identifications against number of runs. The sensitivity curves indicate how far identification depth is from saturation as the number of runs increases.

**Fig S8.**
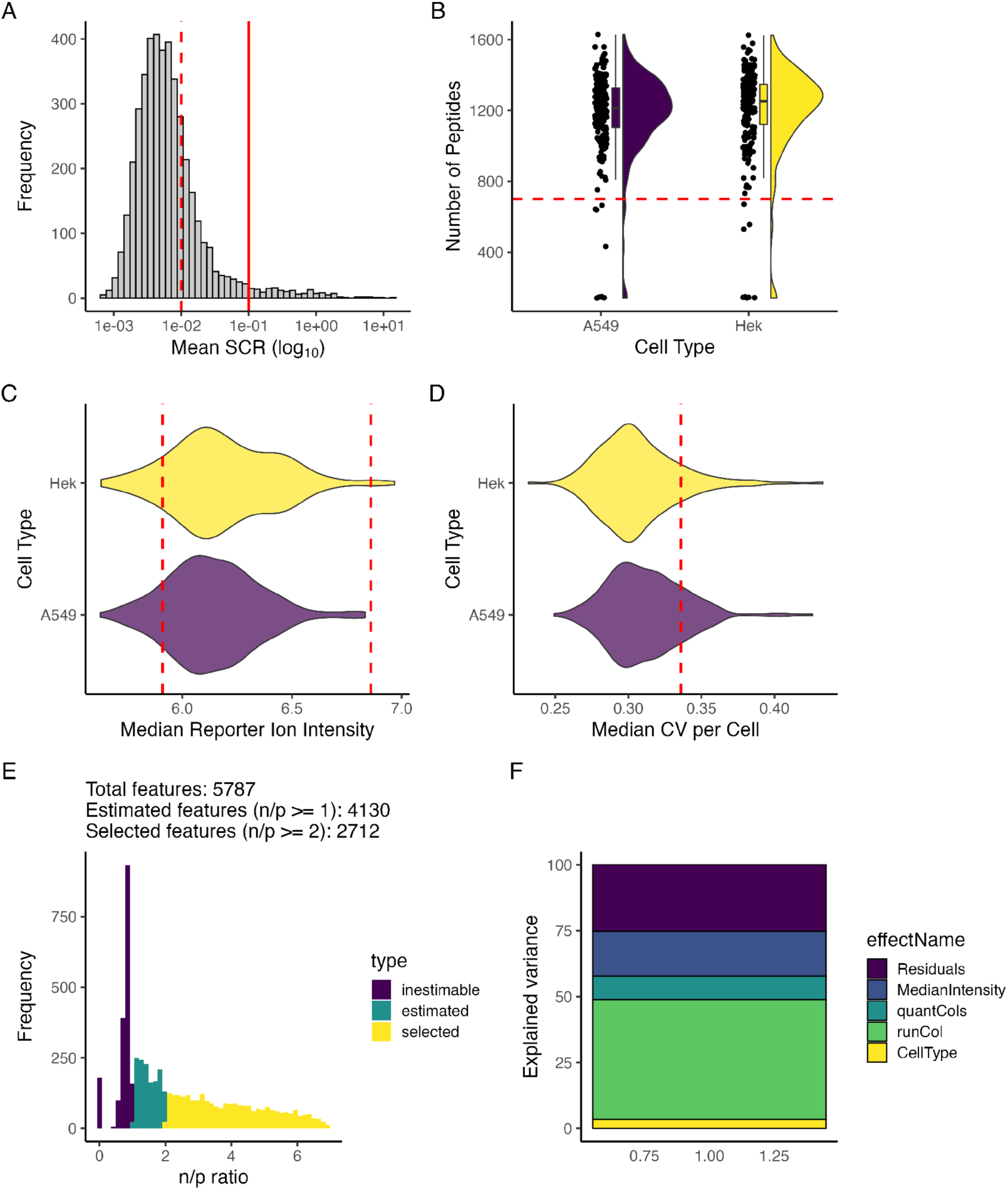
HEK/A549 SCP Reporting (Formaldehyde): Data filtering and selection for scplainer-based modeling. A) Mean single-cell to carrier ratio. B) The number of identified peptides per cell. C) Median reporter ion intensity. D) Median CV per cell, calculated from proteins with at least 3 identified peptides. E) n/p ratio for peptide features after filtering. A n/p ratio of >= 2 was used to select features for quantification. F) The fraction of variance explained by each of the named effects described in the model. Dashed red lines indicate cutoffs used to filter the data.

**Fig S9.**
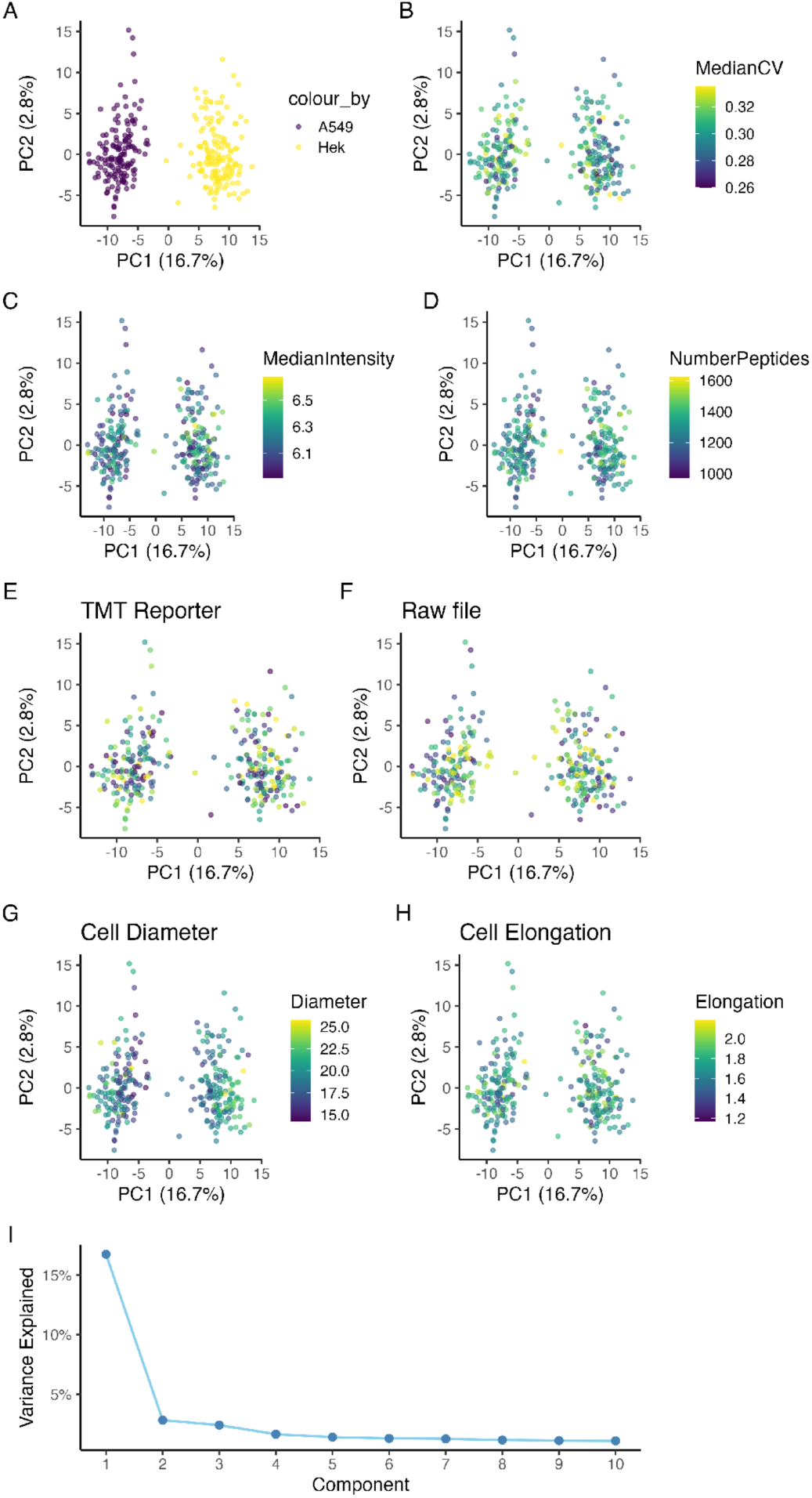
HEK/A549 SCP Reporting (Formaldehyde): PCA analysis. PCA was applied to evaluate dataset quality and structure based on A) Cell type, B) Median CV per cell, C) Median Intensity of peptides per cell, D) Number of Peptides identified per cell, E) The TMT reporter used for individual cells (128C-135N), F) The raw file/LC-MS/MS run, G) Cell diameter from cellenONE metadata, H) Cell elongation from cellenONE metadata. I) A scree plot showing the fraction of variance explained by each of the first ten principal components.

**Fig S10.**
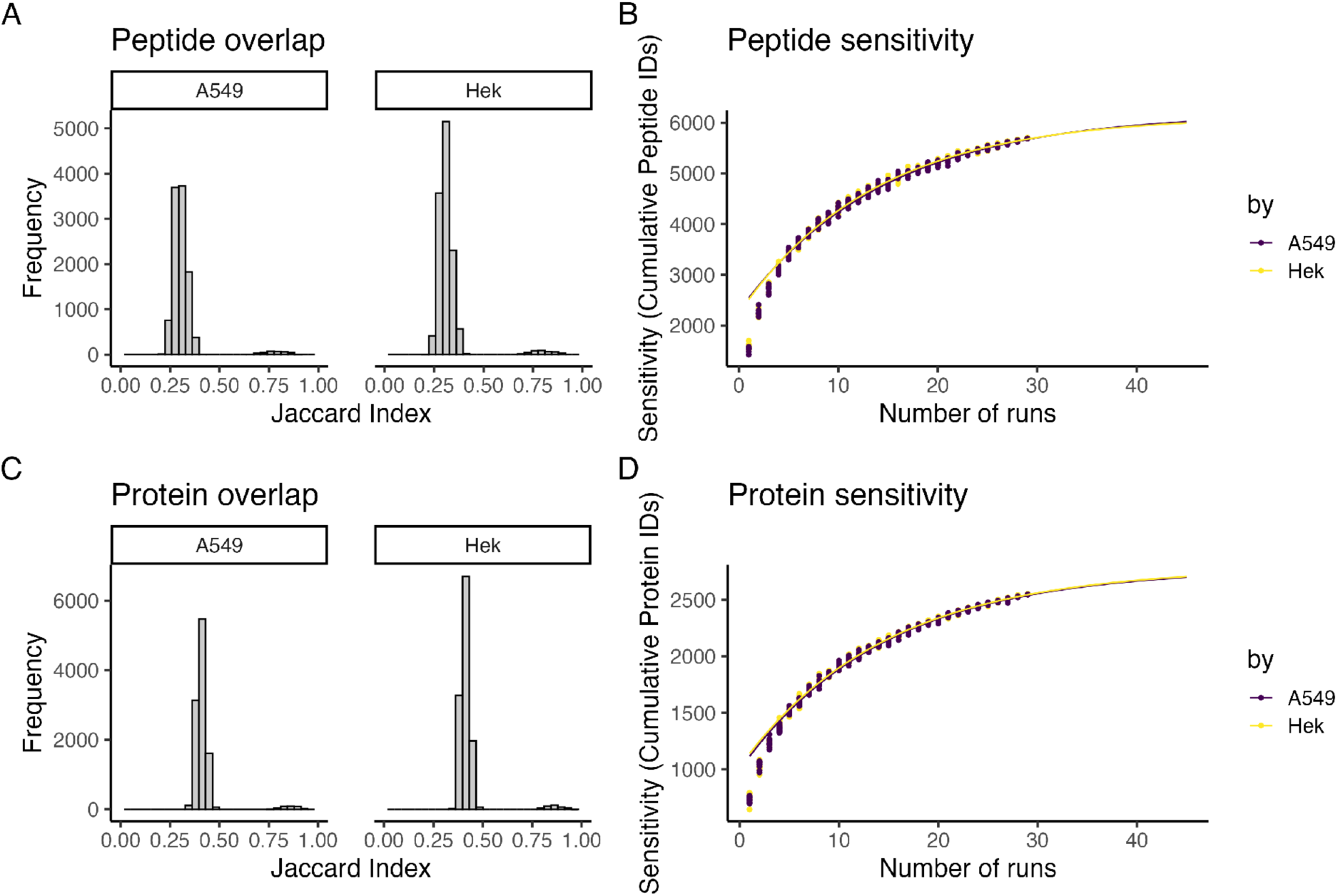
HEK/A549 SCP Reporting (Formaldehyde): Peptide and protein sensitivity and completeness. A) Distribution of pairwise Jaccard indices of peptide identifications between cells, split by cell type. B) Cumulative peptide identifications as a function of the number of runs included, with a fitted saturation curve. C) Pairwise Jaccard indices of protein identifications. D) Cumulative protein identifications against number of runs. The sensitivity curves indicate how far identification depth is from saturation as the number of runs increases.

**Fig S11.**
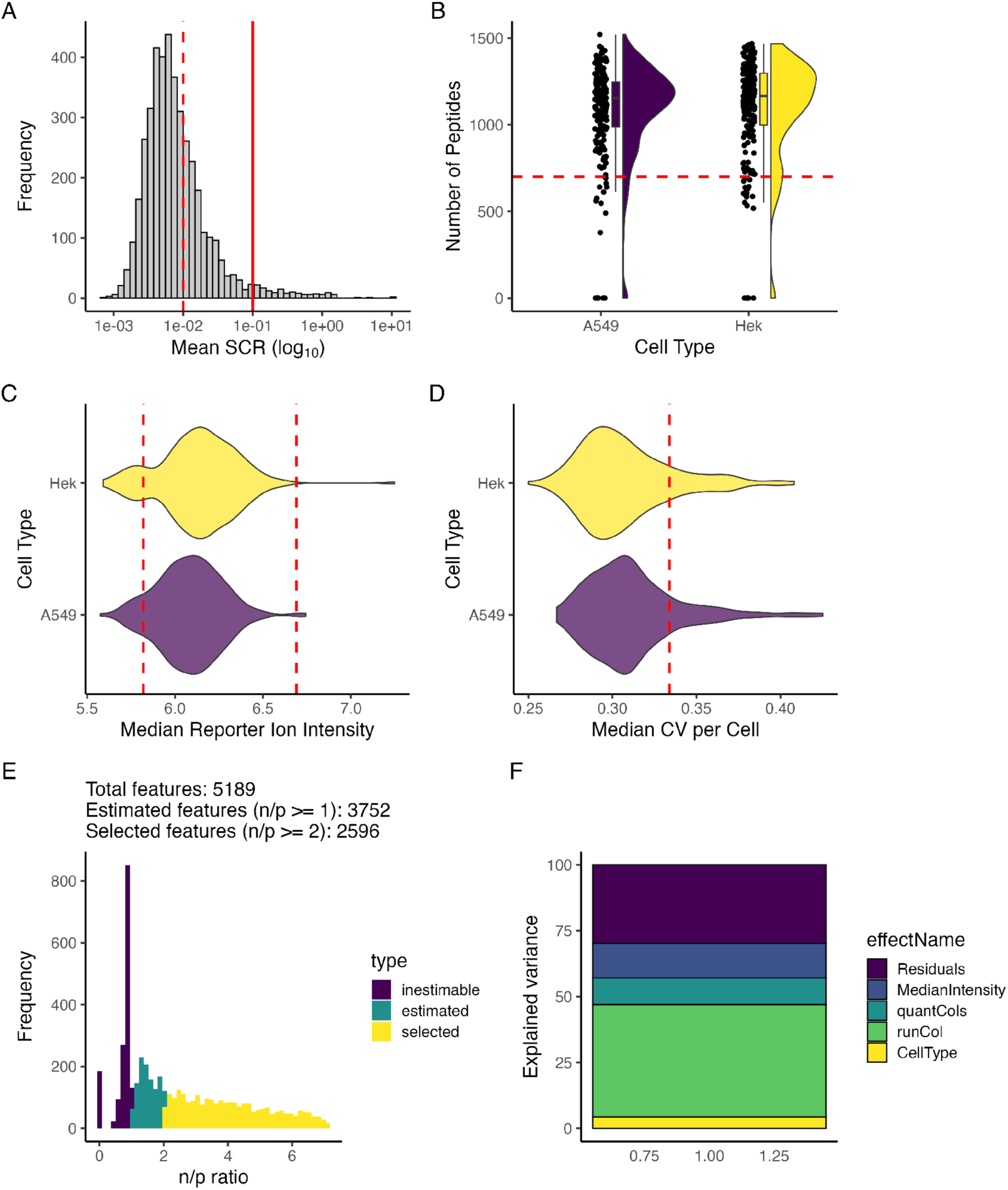
HEK/A549 SCP Reporting (Methanol): Data filtering and selection for scplainer-based modeling. A) Mean single-cell to carrier ratio. B) The number of identified peptides per cell. C) Median reporter ion intensity. D) Median CV per cell, calculated from proteins with at least 3 identified peptides. E) n/p ratio for peptide features after filtering. A n/p ratio of >= 2 was used to select features for quantification. F) The fraction of variance explained by each of the named effects described in the model. Dashed red lines indicate cutoffs used to filter the data.

**Fig S12.**
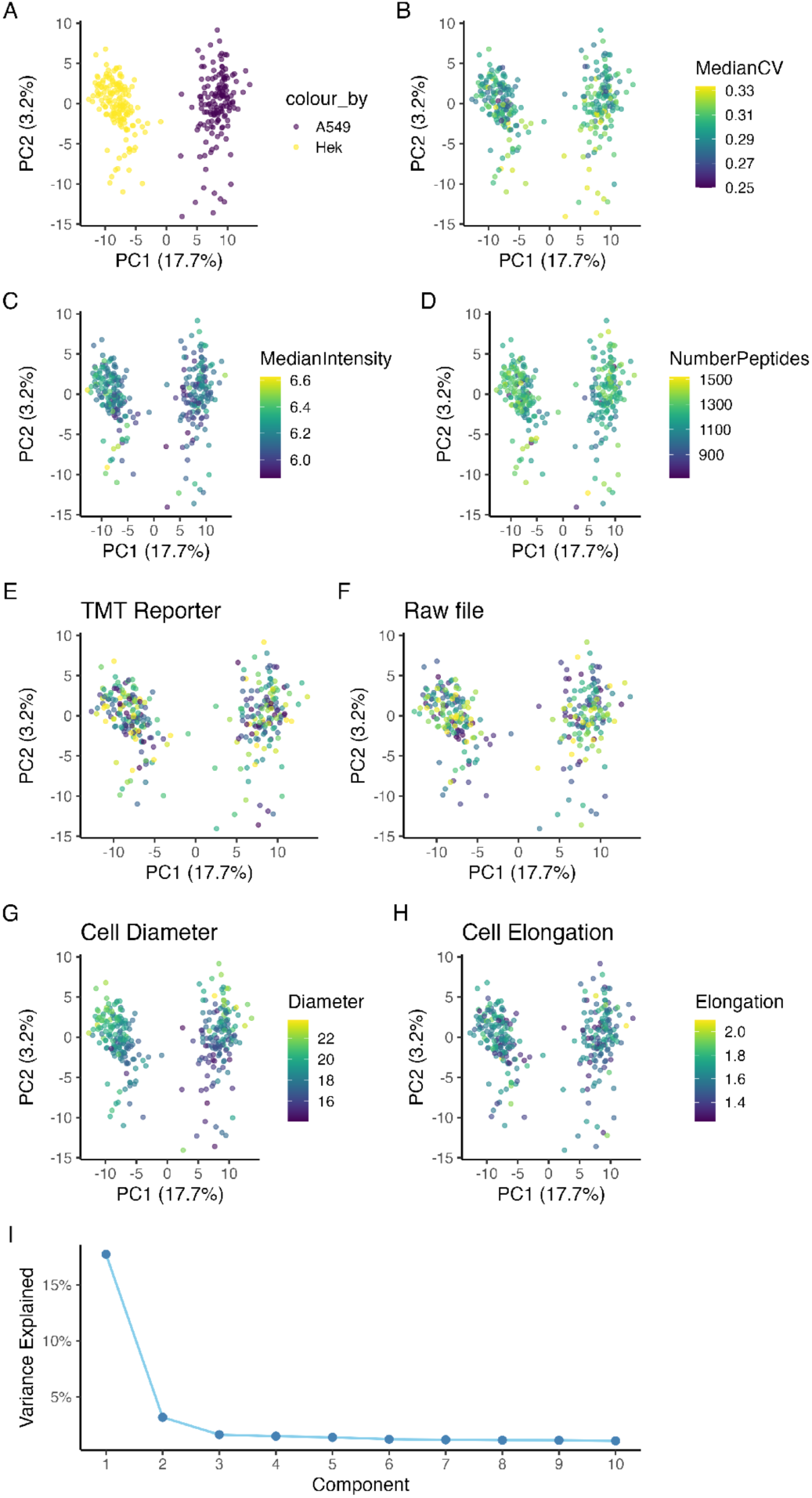
HEK/A549 SCP Reporting (Methanol): PCA analysis. PCA was applied to evaluate dataset quality and structure based on A) Cell type, B) Median CV per cell, C) Median Intensity of peptides per cell, D) Number of Peptides identified per cell, E) The TMT reporter used for individual cells (128C-135N), F) The raw file/LC-MS/MS run, G) Cell diameter from cellenONE metadata, H) Cell elongation from cellenONE metadata. I) A scree plot showing the fraction of variance explained by each of the first ten principal components.

**Fig S13.**
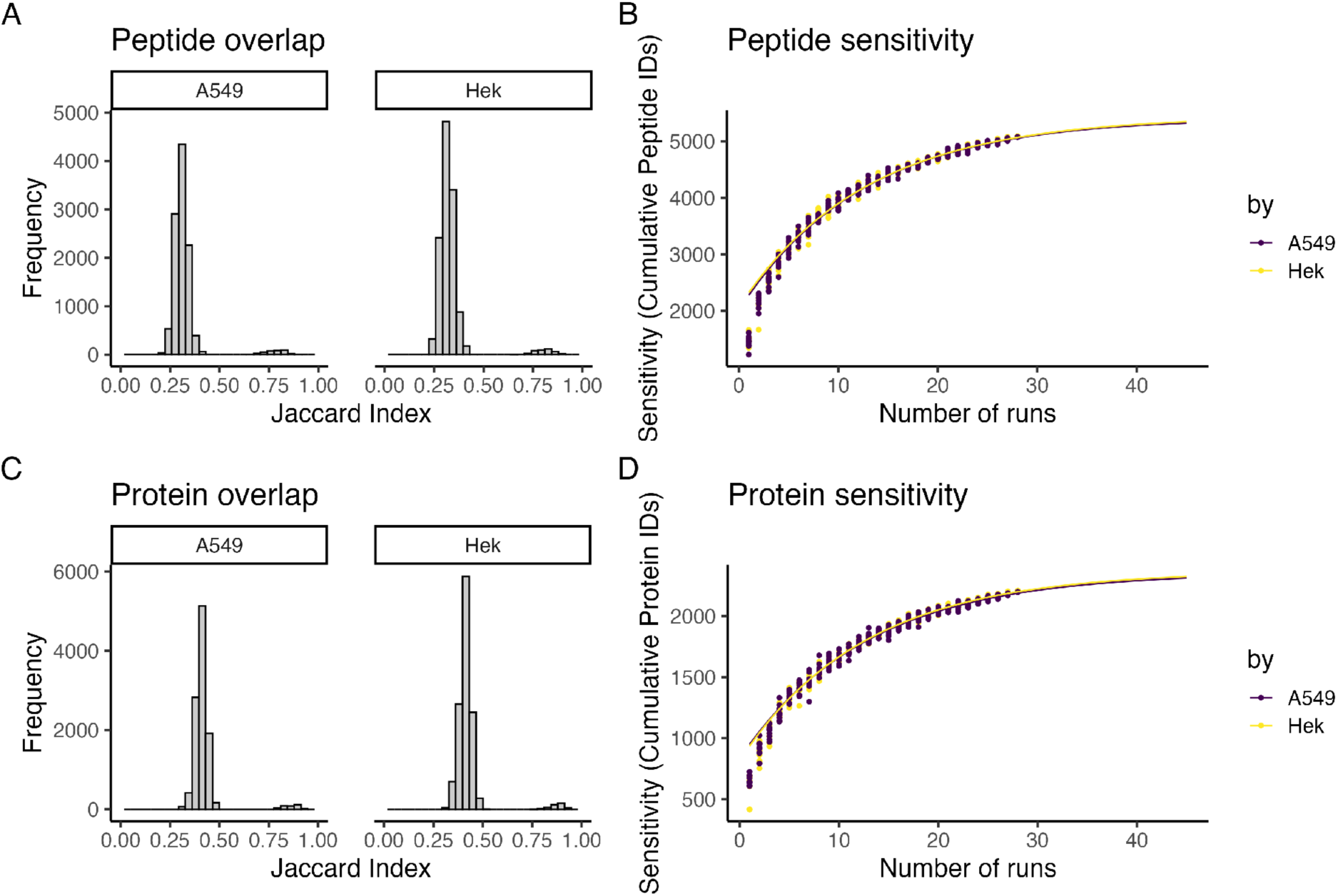
HEK/A549 SCP Reporting (Methanol): Peptide and protein sensitivity and completeness. A) Distribution of pairwise Jaccard indices of peptide identifications between cells, split by cell type. B) Cumulative peptide identifications as a function of the number of runs included, with a fitted saturation curve. C) Pairwise Jaccard indices of protein identifications. D) Cumulative protein identifications against number of runs. The sensitivity curves indicate how far identification depth is from saturation as the number of runs increases.

**Fig S14.**
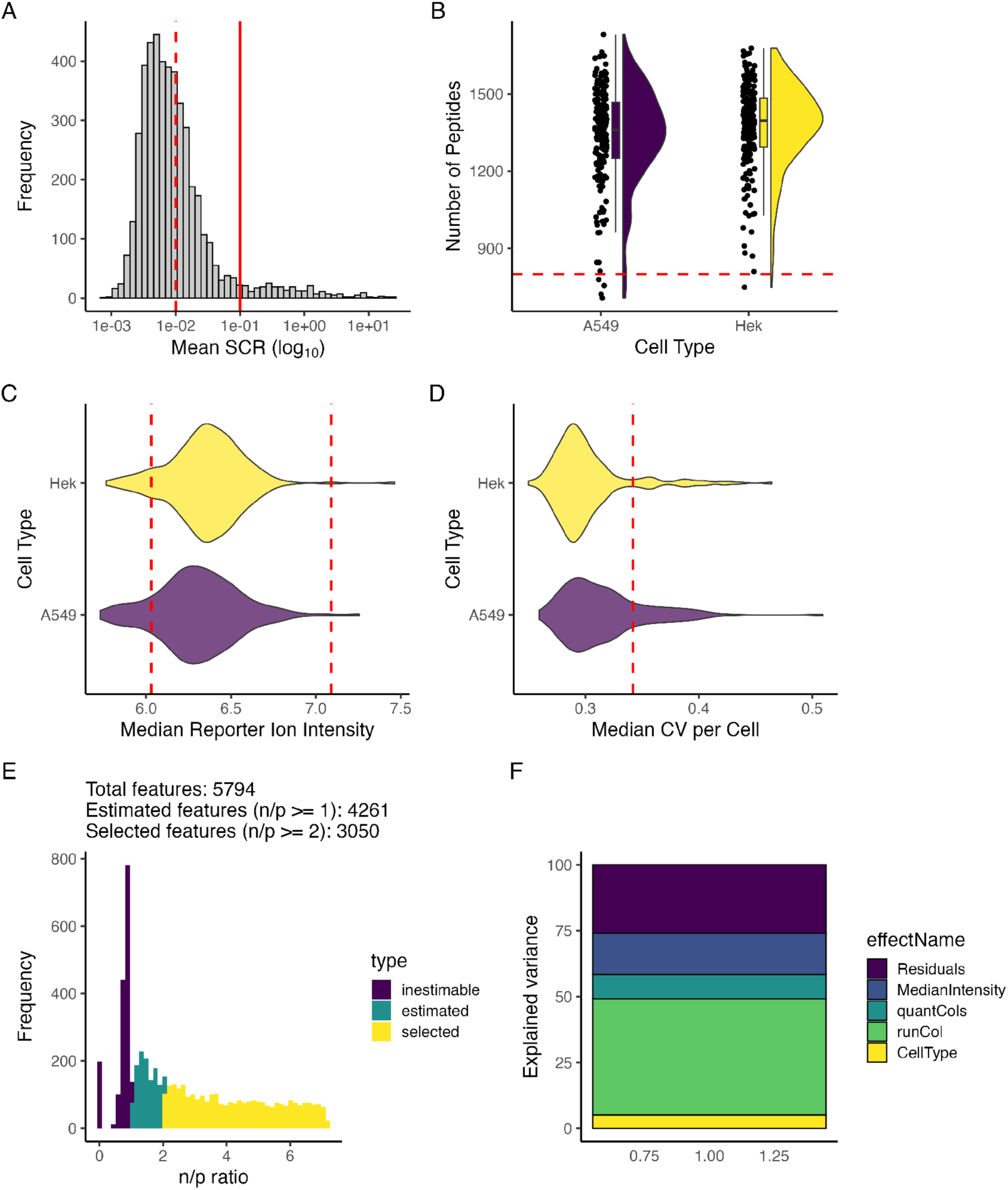
HEK/A549 SCP Reporting (Formaldehyde & Methanol): Data filtering and selection for scplainer-based modeling. A) Mean single-cell to carrier ratio. B) The number of identified peptides per cell. C) Median reporter ion intensity. D) Median CV per cell, calculated from proteins with at least 3 identified peptides. E) n/p ratio for peptide features after filtering. A n/p ratio of >= 2 was used to select features for quantification. F) The fraction of variance explained by each of the named effects described in the model. Dashed red lines indicate cutoffs used to filter the data.

**Fig S15.**
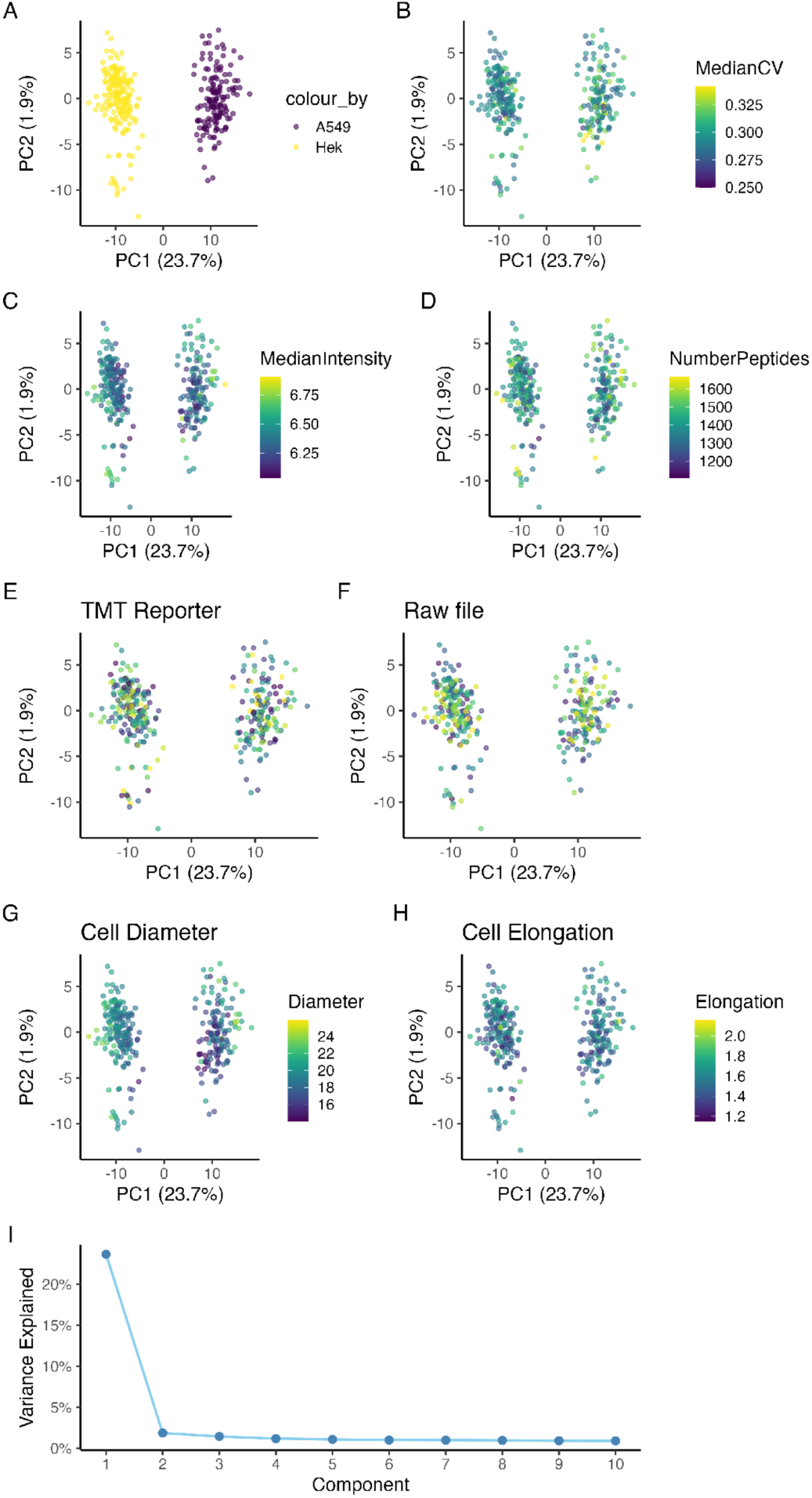
HEK/A549 SCP Reporting (Formaldehyde & Methanol): PCA analysis. PCA was applied to evaluate dataset quality and structure based on A) Cell type, B) Median CV per cell, C) Median Intensity of peptides per cell, D) Number of Peptides identified per cell, E) The TMT reporter used for individual cells (128C-135N), F) The raw file/LC-MS/MS run, G) Cell diameter from cellenONE metadata, H) Cell elongation from cellenONE metadata. I) A scree plot showing the fraction of variance explained by each of the first ten principal components.

**Fig S16.**
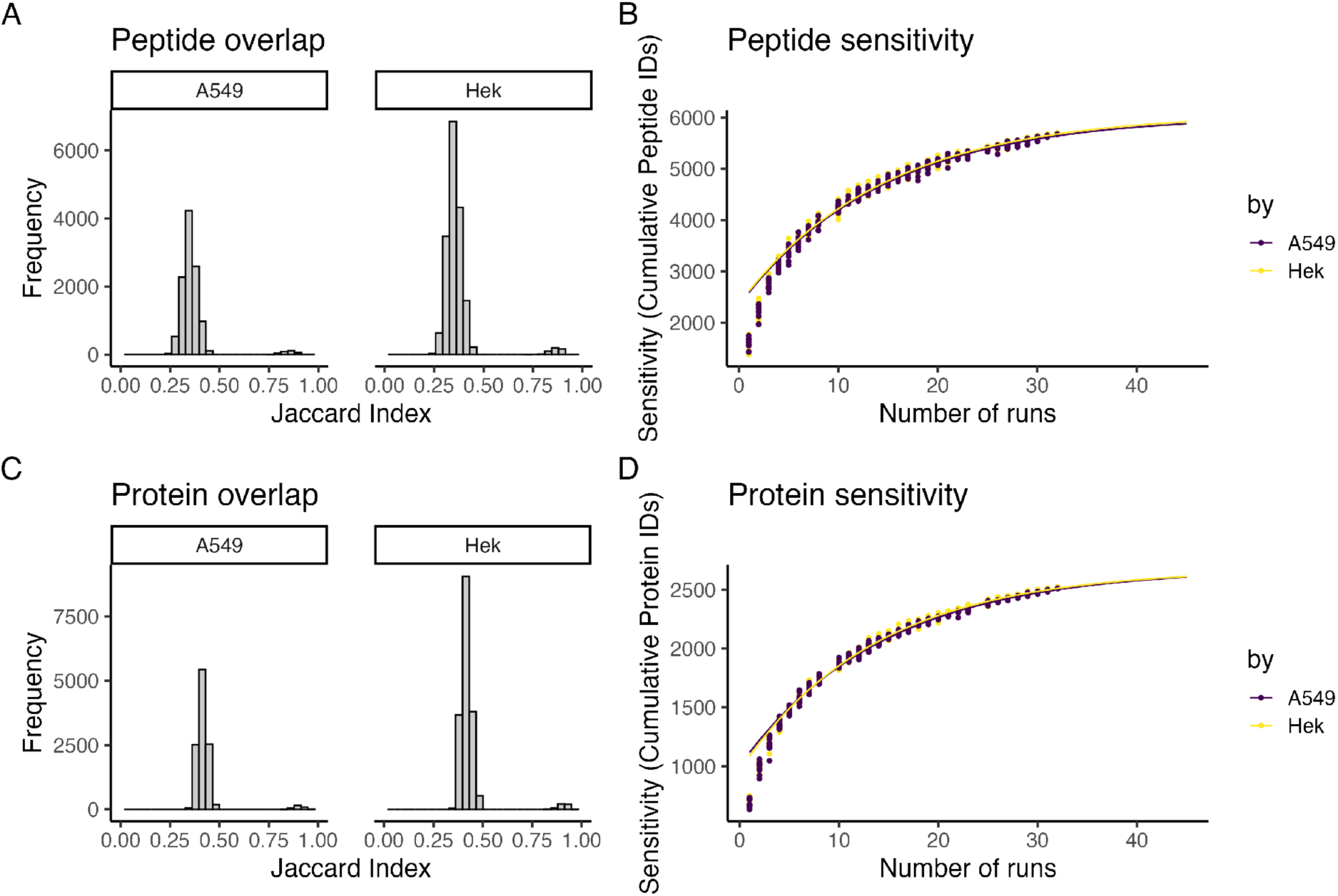
HEK/A549 SCP Reporting (Formaldehyde & Methanol): Peptide and protein sensitivity and completeness. A) Distribution of pairwise Jaccard indices of peptide identifications between cells, split by cell type. B) Cumulative peptide identifications as a function of the number of runs included, with a fitted saturation curve. C) Pairwise Jaccard indices of protein identifications. D) Cumulative protein identifications against number of runs. The sensitivity curves indicate how far identification depth is from saturation as the number of runs increases.

**Fig S17.**
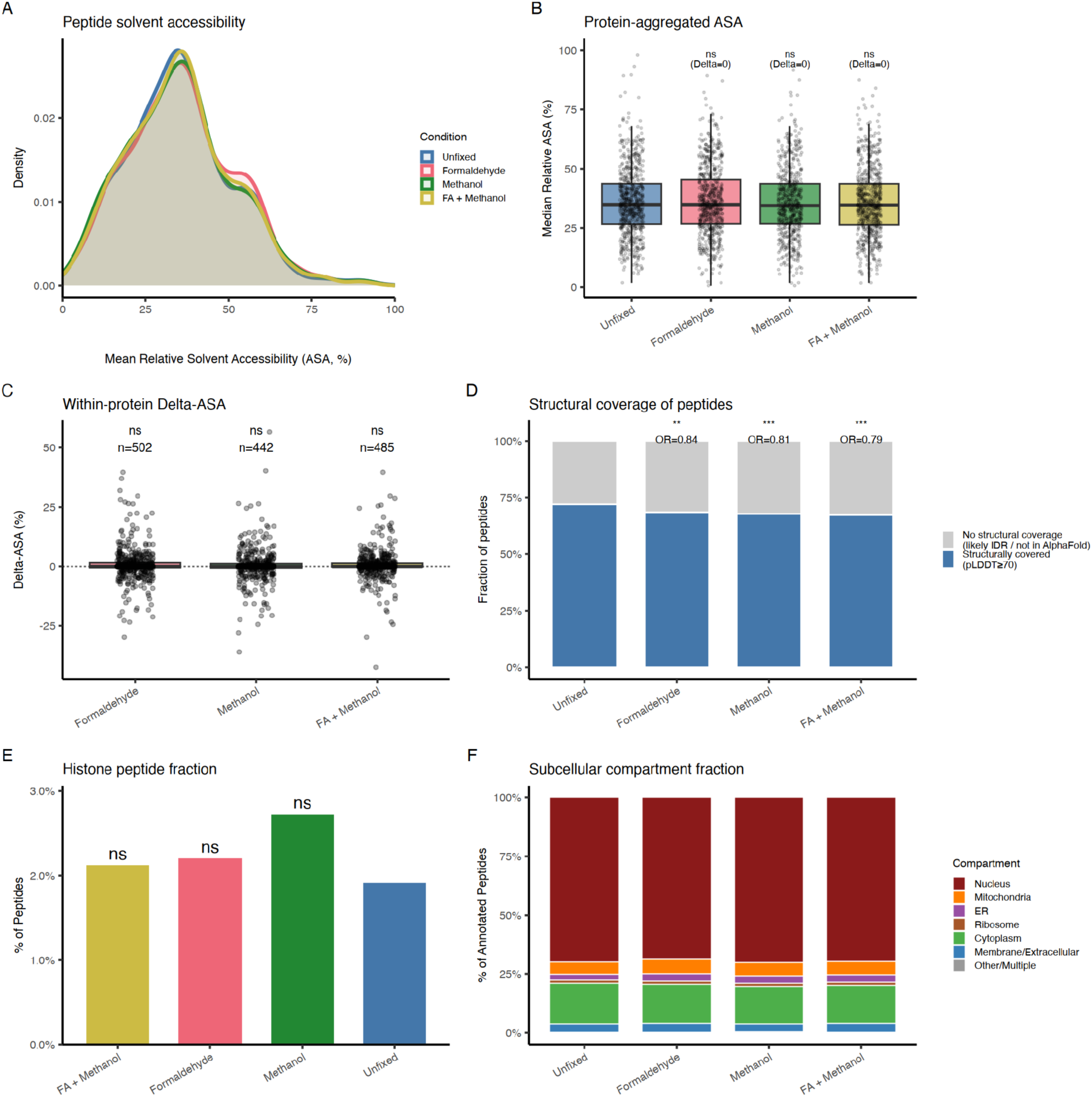
Fixation has a marginal bias towards less structured regions of the proteome, and overall does not deplete IDs from given subcellular compartments for SCP samples. A) Distribution of mean relative solvent accessibility for identified peptides derived from AlphaFold structures. B) Per-protein aggregated mean solvent accessibility. C) Per-protein changes in mean solvent accessibility for identified proteins from fixed samples, relative to the unfixed samples. D) Fraction of peptides falling within structured regions of a protein, where pLDDT >=70 is used as a proxy for structure. E) Fraction of peptides derived from histones – a class previously described as sensitive to fixation. F) Fraction of identified peptides that are annotated as derived from proteins corresponding to different subcellular compartments. Panels B and C use paired Wilcoxon tests, and panels D and E use Fisher exact test with Benjamini-Hochberg correction. * = p < 0.05.

**Fig S18.**
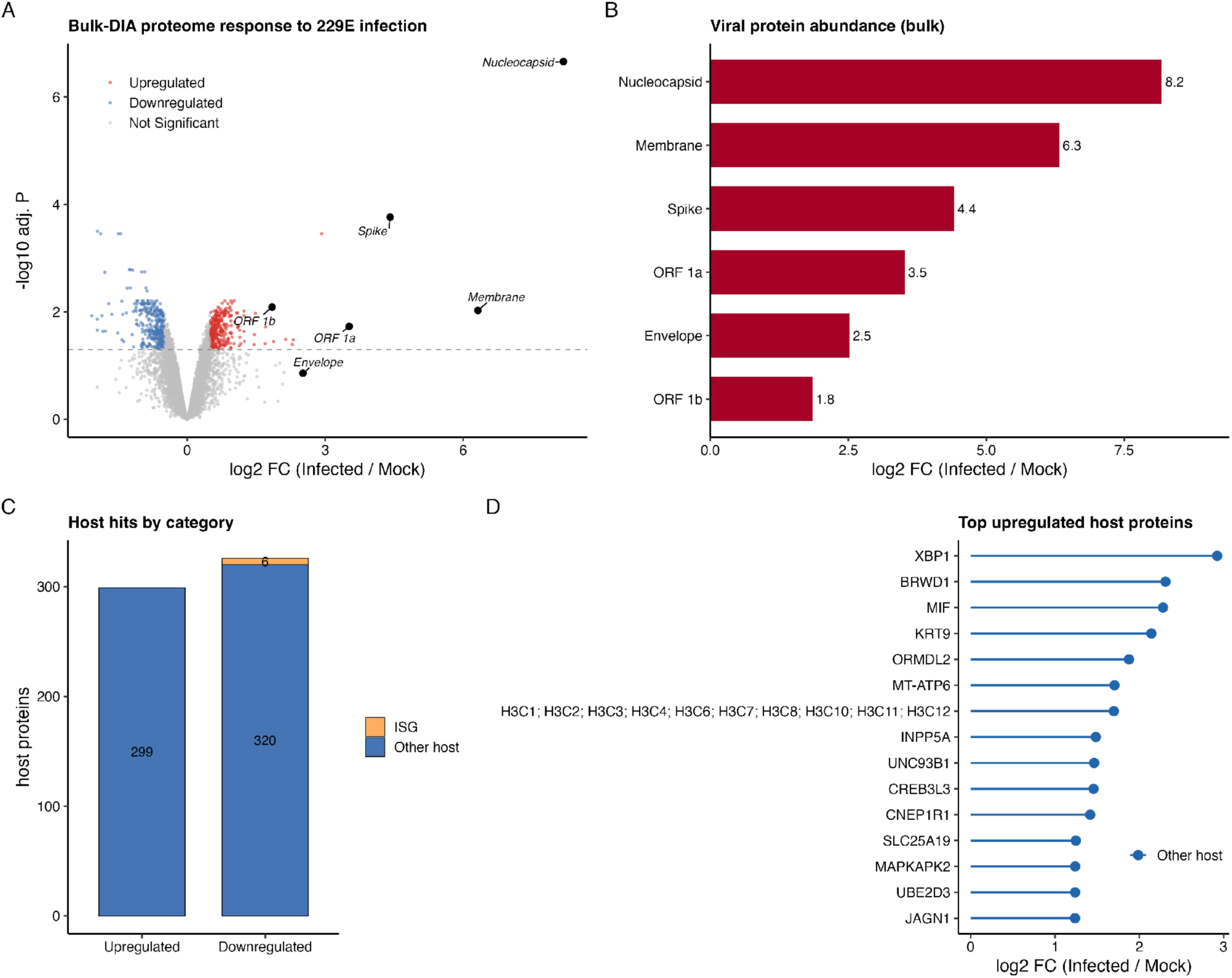
Infection of Huh7 cells with HCoV-229E shows few large-scale changes in host gene expression. Huh7 cells were infected with HCoV-229E at MOI 1 for 20h or mock-infected and analysed by data-independent acquisition. A) Volcano plot with viral proteins highlighted. B) DIA-based quantification of viral gene expression. C) Host proteins showing significant changes in their abundance, categorised into interferon-stimulated genes and other genes. D) The top 15 host proteins with the greatest increases in their abundance. Significance was determined as adjusted p-value <= 0.05, and with an absolute fold change of greater than +/- 0.5 log_2_.

**Fig S19.**
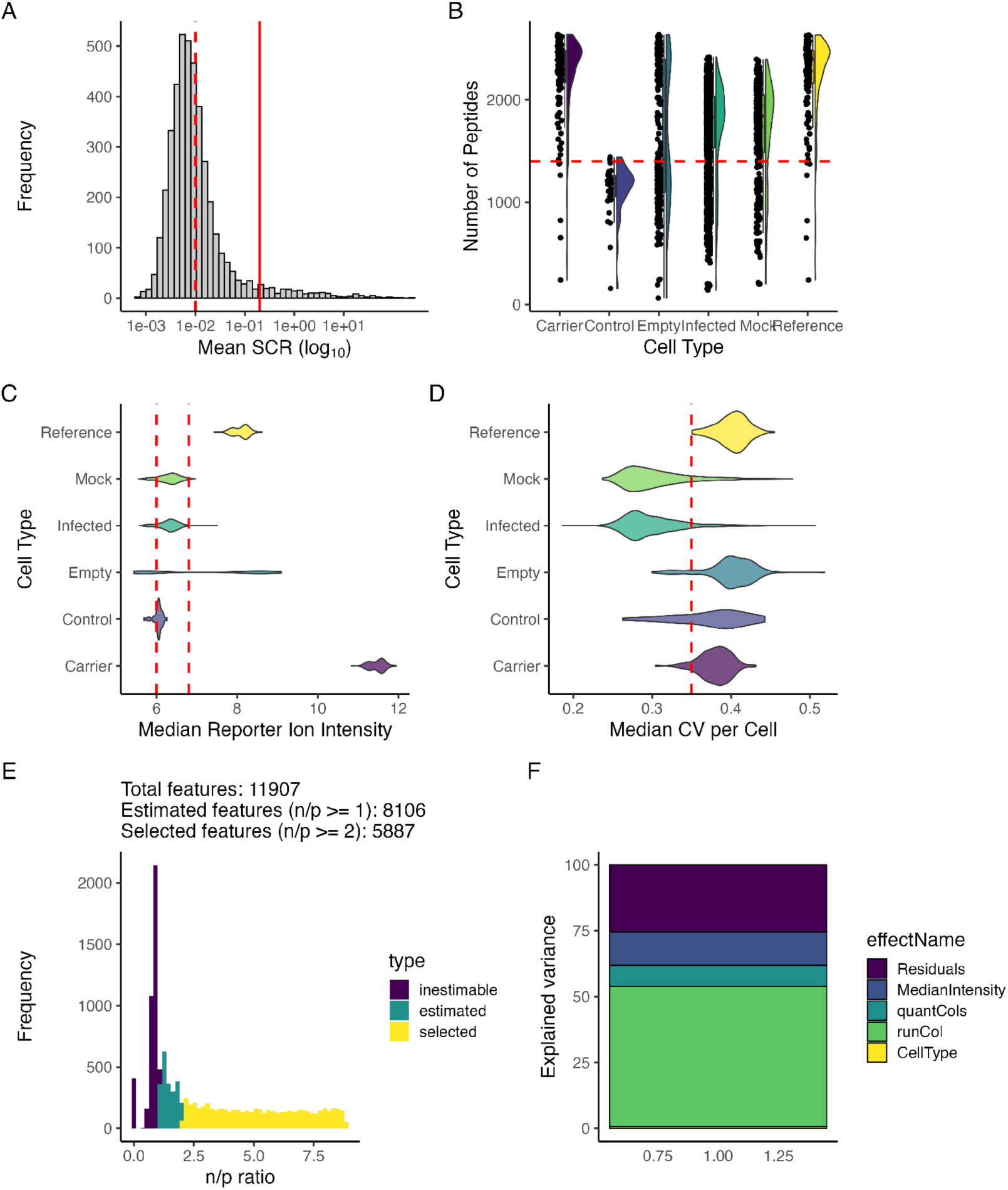
HCoV-229E SCP Reporting: Data filtering and selection for scplainer-based modeling. A) Mean single-cell to carrier ratio. B) The number of identified peptides per cell. C) Median reporter ion intensity. D) Median CV per cell, calculated from proteins with at least 3 identified peptides. E) n/p ratio for peptide features after filtering. A n/p ratio of >= 2 was used to select features for quantification. F) The fraction of variance explained by each of the named effects described in the model. Dashed red lines indicate cutoffs used to filter the data.

**Fig S20.**
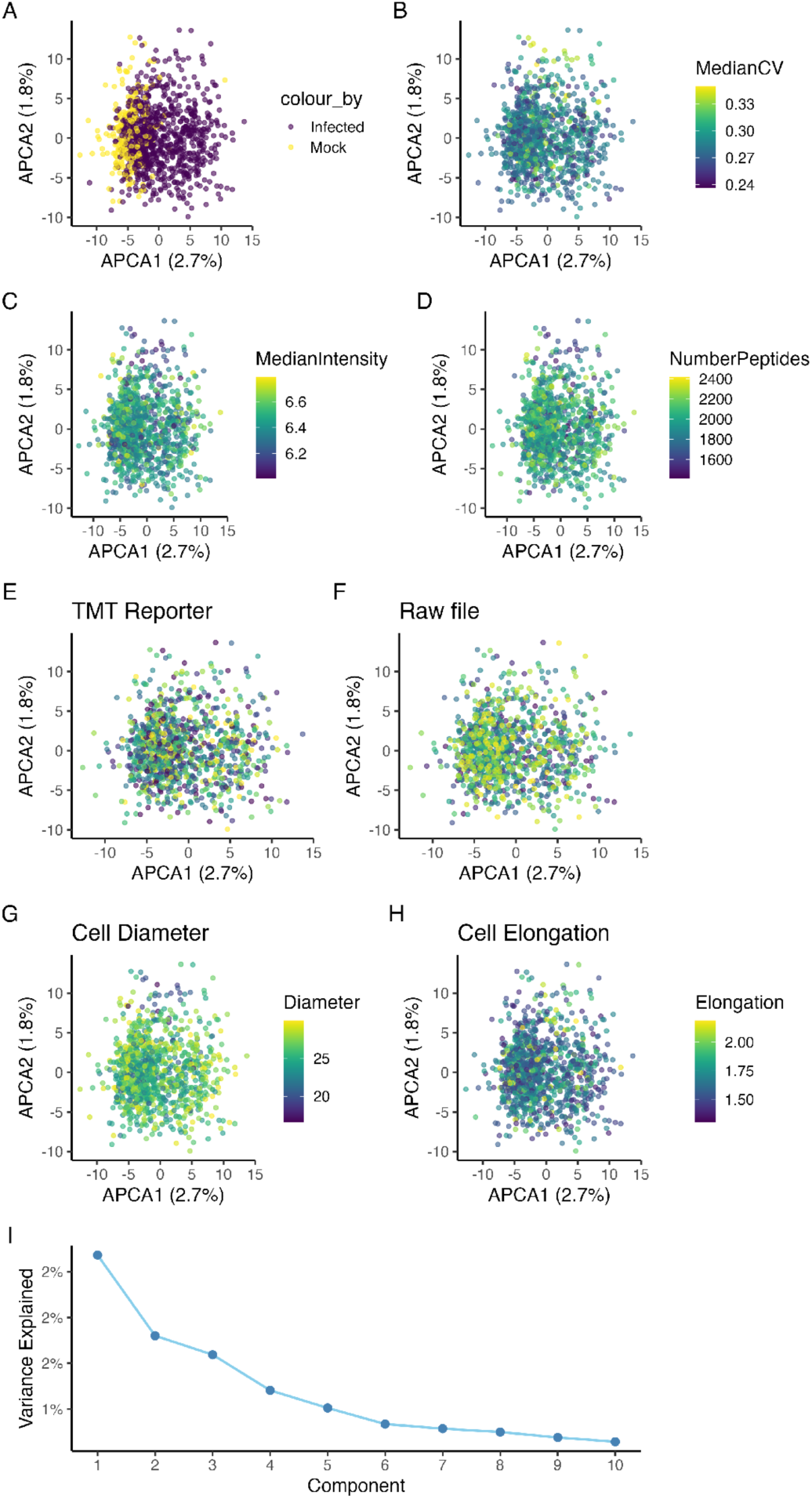
HCoV-229E SCP Reporting: PCA analysis. PCA was applied to evaluate dataset quality and structure based on A) Cell type, B) Median CV per cell, C) Median Intensity of peptides per cell, D) Number of Peptides identified per cell, E) The TMT reporter used for individual cells (128C-135N), F) The raw file/LC-MS/MS run, G) Cell diameter from cellenONE metadata, H) Cell elongation from cellenONE metadata. I) A scree plot showing the fraction of variance explained by each of the first ten principal components.

**Fig S21.**
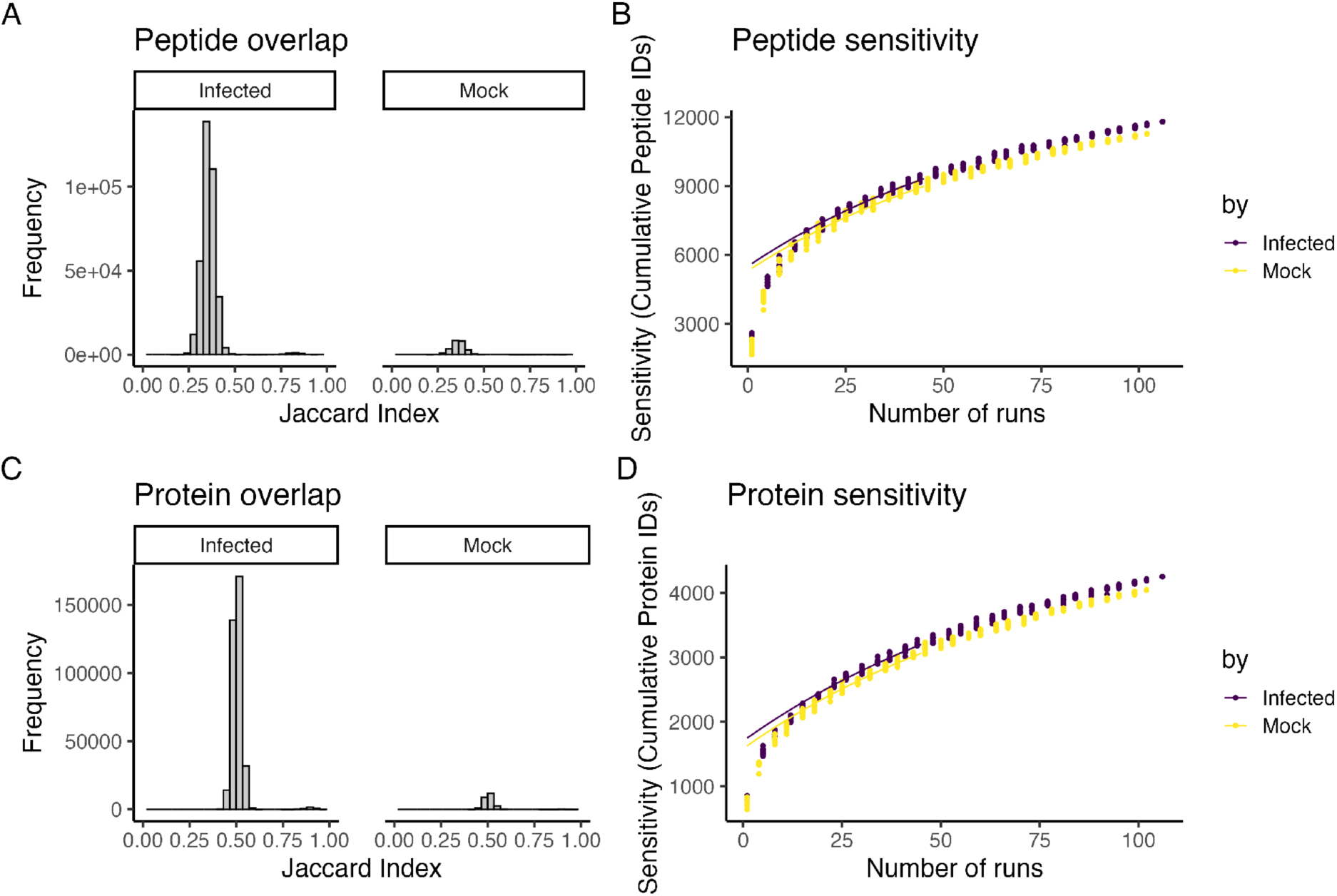
HCoV-229E SCP Reporting: Peptide and protein sensitivity and completeness. A) Distribution of pairwise Jaccard indices of peptide identifications between cells, split by cell type. B) Cumulative peptide identifications as a function of the number of runs included, with a fitted saturation curve. C) Pairwise Jaccard indices of protein identifications. D) Cumulative protein identifications against number of runs. The sensitivity curves indicate how far identification depth is from saturation as the number of runs increases.

